# Binding-partner occlusion by the E-cadherin intracellular domain shields β-catenin from degron-directed degradation

**DOI:** 10.64898/2026.12.21.775843

**Authors:** Jonathan B. Trapani, Kailey P. Caroland, Gemma Orton, Laura Friggeri, Margaret Weiss, Alex Lombardo, Anna Schwarzkopf, Allison McCabe, Blen Hadgu, Shiloh Branson, Lauren Schnitkey, Dylan Corcoran, Curtis A. Thorne, David J. Robbins, Yashi Ahmed, Ethan Lee

**Affiliations:** Department of Cell and Developmental Biology, Vanderbilt University, Nashville, TN, USA; Department of Pathology, Microbiology, and Immunology, Vanderbilt University Medical Center, Nashville, TN, USA; Department of Cellular and Molecular Medicine, University of Arizona, Tucson, Arizona, USA; Department of Oncology, Lombardi Comprehensive Cancer Center, Georgetown University, Washington, DC 20057, USA; Department of Molecular and Systems Biology, Geisel School of Medicine, Dartmouth College, Hanover, NH 03755, USA; Vanderbilt Ingram Cancer Center, Vanderbilt University School of Medicine, Nashville, TN 37232, USA

## Abstract

Aberrant Wnt/β-catenin signaling drives colorectal cancer and other malignancies. The effector, β-catenin, is an attractive target, but it is also essential for adherens junctions, and its degradation carries the major risk of significant on-target toxicity. In this study, we use a dTAG degron knocked into endogenous *CTNNB1* as a chemical-genetic proxy for a β-catenin proteolysis-targeting chimera (PROTAC). We show that dTAG^V^-1 preferentially degrades cytoplasmic/nuclear β-catenin (the Wnt signaling pool) compared to the membrane-associated, cadherin-bound pool, reduces Wnt target gene expression, and decreases growth and viability of HCT116 colorectal cancer spheroids. In investigating whether binding partners govern this selectivity, we found that both membrane-tethered E-cadherin and the soluble E-cadherin intracellular domain protect β-catenin from degradation, whereas Axin, the β-catenin destruction complex component that binds further from the degron tag than E-cadherin, does not. Taken together, we demonstrate that occlusion by a binding partner can govern susceptibility to PROTAC-directed degradation, with implications for sparing the membrane pool of β-catenin and designing degraders against complexed targets.

## INTRODUCTION

Wnt signaling is a highly evolutionarily conserved cell signaling pathway that regulates fundamental cell processes, including cell polarity, proliferation, migration, and differentiation across metazoans^1–15^. In humans, Wnt signaling is essential for development^16–18^, tissue maintenance^19,20^, and tissue regeneration^21,22^ in essentially all organ systems^23–25^. Dysregulation of the Wnt pathway is implicated in a broad spectrum of human diseases^23–25^, making it an attractive target for therapeutic intervention.

The Wnt signaling pathway modulates cell behavior by regulating gene expression through its key effector, β-catenin. In the absence of Wnt ligand, cytoplasmic β-catenin levels are maintained at low levels by the β-catenin destruction complex^26–29^. Within this complex, β-catenin is phosphorylated and ubiquitinated, targeting it for degradation by the 26S proteasome^30,31,32^. In the nucleus, Groucho/TLE transcriptional co-repressors remain bound to TCF/LEF transcription factors to repress Wnt target genes^33^. Binding of Wnt ligand to Frizzled and LRP5/6 co-receptors drives assembly of the multiprotein complex signalosome at the plasma membrane^29,34–36^. The signalosome leads to the subsequent disassembly of the β-catenin destruction complex, accumulation of cytoplasmic β-catenin, and translocation of β-catenin to the nucleus^33,37,38^. In the nucleus, β-catenin displaces Groucho/TLE and activates TCF/LEF-dependent transcription of Wnt target genes^39,40^.

While Wnt signaling has been implicated in numerous diseases^41–44^, much of the interest in therapeutically targeting the Wnt pathway has focused on its role in cancer. Most Wnt-driven cancers, particularly colorectal cancer, arise from mutations in APC or β-catenin^45–47^. Additionally, hepatoblastoma is near universally driven by activating β-catenin mutations, and approximately a third of hepatocellular malignancies are Wnt-driven^45,48^, as are significant portions of uterine, gastric, pancreatic, and thyroid tumors^49–51^. Despite the importance of Wnt signaling in cancer, there are no FDA-approved drugs that target the Wnt pathway in this disease context^52^.

Most drugs that target the Wnt pathway, including Wnt ligand inhibitors, Wnt receptor inhibitors, and destruction complex agonists, act upstream of these APC and β-catenin mutations^52–54^. Inhibitors that target the interactions of β-catenin with transcription factors and transcriptional co-activators have been developed^55–59^, but β-catenin binds numerous partners in different pathological contexts^60,61^, and, thus, an alternative and potentially more broadly effective strategy involves directly targeting β-catenin. Direct therapeutic targeting of β-catenin presents two major challenges: its lack of enzymatic activity and obvious druggable pockets, which complicates conventional small-molecule inhibition, and its essential structural role in adherens junctions at the plasma membrane. Several alternative strategies have been explored to overcome the limitations of conventional targeting, including molecular glues^62^, small-molecule destabilizers^63–65^, kinase recruiting drugs^66^, antisense oligonucleotides^67–69^, ubiquibodies^70^, and proteolysis targeting chimeras (PROTACs)^71–73^. However, preserving the structural function of membrane-associated β-catenin remains a distinct challenge. Membrane-associated β-catenin binds E-cadherin and is required for cadherin stability^74–76,77^, and its loss compromises tissue structure and function and reduces survival in mice^78–81^. Moreover, loss of membrane β-catenin and E-cadherin can result in worse cancer prognosis and more metastatic cancers^82,83^. Whether the cytoplasmic/nuclear and membrane-associated pools of β-catenin can be differentially targeted is still not clear.

PROTACs have historically been more effective at degrading cytoplasmic/nuclear proteins than membrane proteins^84–86^. In this study, we sought to determine whether this property of PROTACs, together with the tight association between cadherins and β-catenin, could be exploited to selectively target cytoplasmic/nuclear β-catenin rather than its membrane-associated, cadherin-bound form using the dTAG proteolysis system. Using a β-catenin-dTAG-HA fusion and the dTAG targeting PROTAC dTAG^V^-1^87,88^ as a chemical-genetic proxy for an endogenously targeting PROTAC, we demonstrate selective degradation of the cytoplasmic/nuclear pool relative to membrane-associated, cadherin-bound β-catenin in cells grown in monolayer and as spheroids, resulting in decreased Wnt target gene expression. We further show that this degradation reduces the growth of the CTNNB1-mutant colorectal cancer cell line HCT116. Finally, we demonstrate that the preference of the degrader for the cytoplasmic pool is strongly influenced by its binding to the intracellular domain of E-cadherin.

## RESULTS

### Generation of a β-catenin dTAG knock-in in HEK293FT and HCT116 cells

β-catenin-targeting PROTACs have previously been shown to be a promising therapeutic strategy for targeting the Wnt signaling pathway in colorectal cancer^71–73,89^. Whether PROTACs preferentially degrade the cytoplasmic and nuclear pools of β-catenin over the membrane-associated pool remains unclear and has important implications for on-target toxicity. To determine whether PROTACs exhibit selectivity for these distinct pools of β-catenin, we generated HEK293FT cells in which an FKBP12^F36V^-HA-tagged construct was knocked in at the C-terminus of endogenous *CTNNB1* via CRISPR knock-in (KI). FKBP12^F36V^ is an established degron tag (dTAG) that is recognized by previously validated, commercially available PROTACs, including the CRL2^VHL^ E3 ligase-recruiting PROTAC dTAG^V^-1^87,90^. HEK293FT cells, an SV40 large T antigen immortalized cell line with epithelial-like morphology, were selected, as they express all components of the Wnt signaling pathway and respond robustly to recombinant Wnt3a^91,92^. Consistent with previous studies, the dTAG-HA sequence was placed at the C-terminus of β-catenin to minimize the functional consequences associated with the regulatory N terminal domain^89,93,94^.

Single-cell sorted clones were screened for successful KI by immunoblotting of β-catenin and HA (**Supplemental Figure S1A**). dTAG-HA-tagged β-catenin was evident by its increased molecular weight and HA immunoreactivity. Select clones were then characterized for Wnt and dTAG^V^-1 responsiveness by immunoblotting for β-catenin and by measuring Wnt pathway activity with the SuperTOPFlash luciferase-based Wnt transcriptional reporter assay (**Figure 1A, Supplemental Figure S1B-D**)^92,95^. Parental HEK293FT cells and a single-cell-sorted clone lacking the dTAG KI served as controls. Partial KI clones were identified by the presence of two distinct β-catenin bands on immunoblot, corresponding to the endogenous and dTAG-HA tagged copies (**Figure 1A**). Following Wnt stimulation, all clones tested exhibited β-catenin stabilization on Western blot and increased TOPFlash Wnt reporter activity, indicating that the dTAG KI did not disrupt Wnt signaling (**Figure 1A**). Both partial and full dTAG KI single cell clonal lines exhibited robust degradation of tagged β-catenin following treatment with dTAG^V^-1 (**Figure 1A**). As expected, no β-catenin degradation was observed in parental HEK293FT cells or in the no KI clonal lines (**Figure 1A**), further supporting successful establishment of the dTAG KI system.

**Figure 1.**
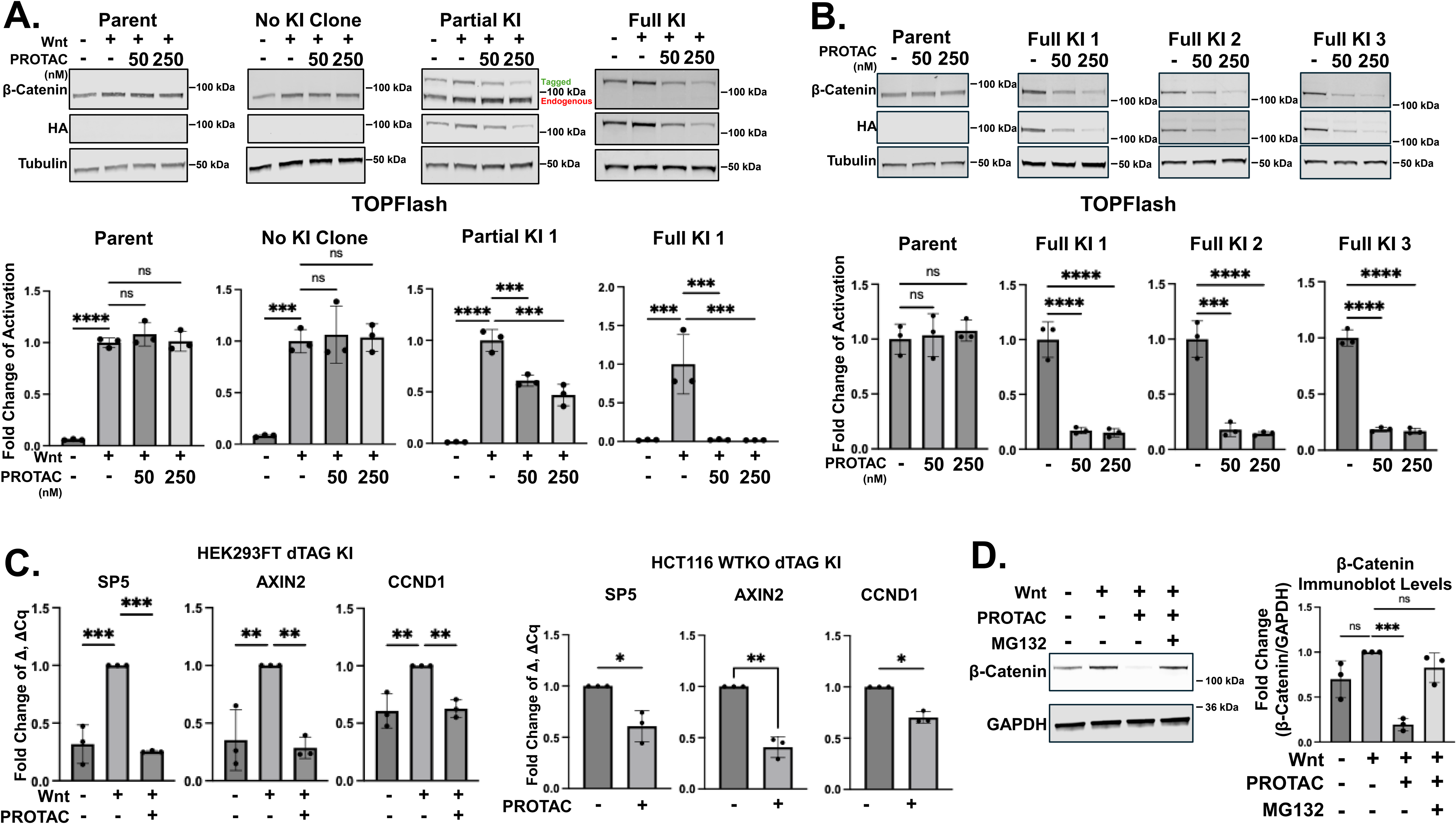
C-terminal dTAG KI enables Wnt3a and dTAG^V^-1 responsive, proteasome-dependent β-catenin degradation. (A) HEK293FT screening. HEK293FT parent cells and HEK293FT clonal colonies isolated by GFP single-cell sorting were screened for dTAG knockin (KI) incorporation at the C-terminus of β-catenin by immunoblotting, and for responsiveness to recombinant Wnt3a and dTAG^V^-1 by immunoblotting and SuperTOPFlash Wnt transcriptional reporter assay. For immunoblotting, cells were treated with 25 ng/mL Wnt3a for 4 h and increasing doses of dTAG^V^-1 for 40 min. For SuperTOPFlash, cells were treated with Wnt3a and dTAG^V^-1 for 24 h to allow luciferase accumulation. (B) HCT116 WTKO screening. HCT116 WTKO parent cells and clonal colonies isolated by mCherry single-cell sorting were assessed as in (A), excluding Wnt3a because HCT116 WTKO cells have elevated Wnt signaling at baseline. (C) RT-qPCR of the Wnt target genes SP5, AXIN2, and CCND1 in HEK293FT and HCT116 WTKO dTAG KI cells treated (−/+ 50 ng/mL Wnt3a, −/+ 50 nM dTAG^V^-1 PROTAC) for 8 h, to validate the SuperTOPFlash Wnt transcriptional reporter assays. HEK293FT full dTAG KI and HCT116 WTKO full dTAG KI 1 were chosen for these and subsequent experiments. (D) MG132 assay. HEK293FT dTAG KI cells were treated with 50 ng/mL Wnt3a and 10 μM of the proteasome inhibitor MG132 for 4 h and 250 nM dTAG^V^-1 for 40 min. Significance was assessed by a two-tailed, unpaired Welch’s t-test (two samples) or a one-way ANOVA with Dunnett’s test (more than two samples), relative to the +Wnt condition (HEK293FT cells) or the DMSO vehicle condition (HCT116 WTKO cells). p < 0.05 was considered significant. *p < 0.05, **p < 0.01, ***p < 0.001, ****p < 0.0001. Immunoblots were representative of three biological replicates. SuperTOPFlash assays were quantified using three technical replicates in each individual graph, with a total of three biological replicates conducted. RT-qPCR quantification included three biological replicates.

To extend these studies to a disease-relevant model, the C-terminal β-catenin dTAG KI was also generated in HCT116 wild-type knockout (WTKO) colorectal cancer cells^96^. HCT116 WTKO cells retain a single copy of mutant β-catenin that bypasses regulation by the β-catenin destruction complex, with the wild-type copy knocked out^96^. Several complete KI HCT116 WTKO clonal lines were tested for dTAG^V^-1 mediated β-catenin degradation and Wnt transcriptional inhibition by immunoblotting and TOPFlash (**Figure 1B**). All KI clones tested showed robust β-catenin degradation and inhibition of Wnt signaling (**Figure 1B**). Importantly, parental HCT116 WTKO cells exhibited no observable β-catenin degradation or Wnt transcriptional inhibition in response to dTAG^V^-1 (**Figure 1B**). HCT116 WTKO cells were not treated with recombinant Wnt3a in this or subsequent experiments, as they exhibit elevated Wnt signaling at baseline.

HEK293FT dTAG KI clone 1 (**Figure 1A**) and HCT116 WTKO dTAG KI clone 1 (**Figure 1B**) were used as representative clones for the remaining experiments. Consistent with the TOPFlash reporter assays, RT-qPCR revealed reduced expression of the Wnt target genes SP5, AXIN2, and CCND1^97^ in both HEK293FT DTAG KI and HCT116 WTKO DTAG KI cells, further supporting the functionality of the dTAG KI system (**Figure 1C**). To confirm that dTAG^V^-1 mediated β-catenin degradation occurred through the ubiquitin proteasome pathway, HEK293FT DTAG KI cells were treated with the proteasomal inhibitor MG132^98^, which reduced dTAG-VHL mediated degradation of β-catenin (**Figure 1D**). These data indicate that dTAG^V^-1 functions through the expected degradation mechanism in our KI cells. Taken together, these data demonstrate the successful generation of dTAG KI cell lines in both HEK293FT and HCT116 WTKO cells, in which β-catenin levels and Wnt pathway activity can be reduced by dTAG^V^-1.

### The C-terminal dTAG does not perturb β-catenin function

Previous studies have shown that C-terminal tagging of β-catenin with fluorescent proteins does not disrupt its ability to bind E-cadherin^94^. However, it is not known whether addition of the dTAG-HA construct similarly preserves β-catenin interactions with its binding partners and its role in the Wnt pathway. We first assessed the capacity of dTAG-HA tagged β-catenin to bind E-cadherin and Axin, key components of adherens junctions and the destruction complex, respectively. To test this, we performed co-immunoprecipitation experiments in parental HEK293FT and HEK293FT dTAG KI cells by overexpressing either E-cadherin or Axin and immunoprecipitating β-catenin to assess its association with each partner (**Figure 2A-B**). dTAG-HA tagged β-catenin co-immunoprecipitated similar amounts of E-cadherin and Axin compared to parental HEK293FT cells when normalized to the amount of β-catenin immunoprecipitated and the amount of overexpressed protein (**Figure 2A-B, S2**). These findings suggest that the addition of the C-terminal dTAG-HA tag does not alter the ability of β-catenin to bind E-cadherin and Axin.

**Figure 2.**
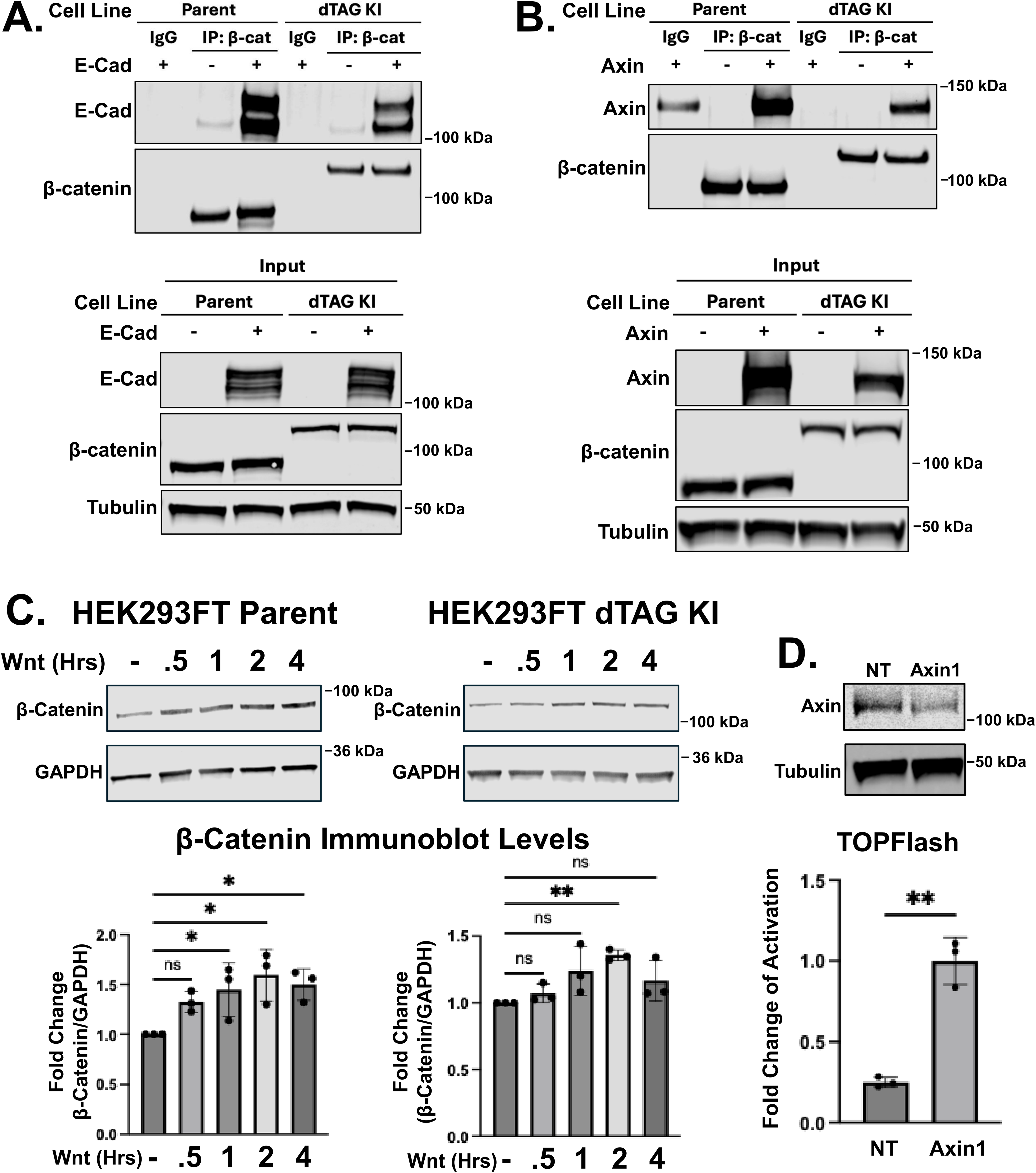
C-terminal dTAG does not alter β-catenin binding partners or Wnt signaling. (A and B) Co-immunoprecipitation of β-catenin (mouse anti-β-catenin, Vanderbilt Antibody and Protein Research Core) from HEK293FT parent and HEK293FT dTAG KI cells overexpressing either E-cadherin (A) or Myc-tagged Axin1 (B). Immunoblots are representative of three independent experiments. (C) Wnt3a time course in HEK293FT parent and dTAG KI cells. Cells were treated with 50 ng/mL Wnt3a for the indicated times and immunoblotted for β-catenin. (D) Axin1 knockdown. HEK293FT dTAG KI cells were treated with two previously published Axin1 siRNAs once a day for 2 d and incubated in regular media for an additional day before collection of cell lysates and SuperTOPFlash assay. Significance was assessed by a two-tailed, unpaired Welch’s t-test (two samples) or an ANOVA with Dunnett’s test (more than two samples). p < 0.05 was considered significant. *p < 0.05, **p < 0.01, ***p < 0.001, ****p < 0.0001. Data for all panels are from three independent experiments each, with the exception of the Axin co-immunoprecipitation assay, which was conducted with four independent experiments.

Having established that parental HEK293FT and HEK293FT dTAG KI cells respond to Wnt3a stimulation (**Figure 1A**), we next assessed the kinetics of β-catenin stabilization in these cell lines. Immunoblotting for β-catenin showed that the parental HEK293FT and HEK293FT dTAG KI lines had similar Wnt responsiveness over a Wnt3a time course, with the most pronounced increase in β-catenin at 2 hours and a plateau by 4 hours (**Figure 2C**). These data indicate that the C-terminal dTAG-HA construct does not impair regulation of β-catenin by the Wnt pathway at the level of ligand and receptor. To directly assess whether β-catenin-dTAG-HA remains regulated by the destruction complex, we performed siRNA knockdown of Axin, the principal scaffolding protein of the β-catenin destruction complex. Knockdown of Axin was previously shown to reduce destruction complex activity, stabilize β-catenin, and increase Wnt signaling^99^. Importantly, Axin KD in the HEK293FT dTAG KI line increased TOPFlash Wnt transcriptional reporter activity, consistent with previous publications using the same prevalidated Axin siRNA in HEK293 FT cells^99^, indicating that the dTAG HA does not alter regulation of β-catenin by the destruction complex (**Figure 2D**).

### dTAG^V^-1 exhibits increased activity for the cytoplasmic/nuclear pool of β-catenin by comparison to the membrane pool

To determine whether dTAG^V^-1 exhibits selectivity for the cytoplasmic/nuclear pool of β-catenin, which is essential for characterizing on-target toxicity of these therapeutics, we performed membrane fractionation in HEK293FT dTAG KI and HCT116 WTKO dTAG KI cells over a range of doses and treatment times with dTAG^V^-1 (**Figure 3A-D, S3A-D**). For the dose-response experiments, increasing concentrations of dTAG^V^-1 were added to cells for 40 minutes^100^, and β-catenin levels in each cell compartment were analyzed via immunoblotting. HEK293FT dTAG KI cells were pre-treated with recombinant Wnt3a whereas HCT116 WTKO cells did not receive Wnt3a as they already exhibit elevated Wnt signaling at baseline. β-catenin was selectively degraded in the cytoplasmic/nuclear compartment relative to the membrane compartment at 25, 50, and 250 nM in both HEK293FT dTAG KI and HCT116 WTKO cells (**Figure 3A-B, Supplemental Figure S3A-B**). These data indicate that dTAG^V^-1 selectively degrades cytoplasmic/nuclear β-catenin at short, acute time points.

**Figure 3.**
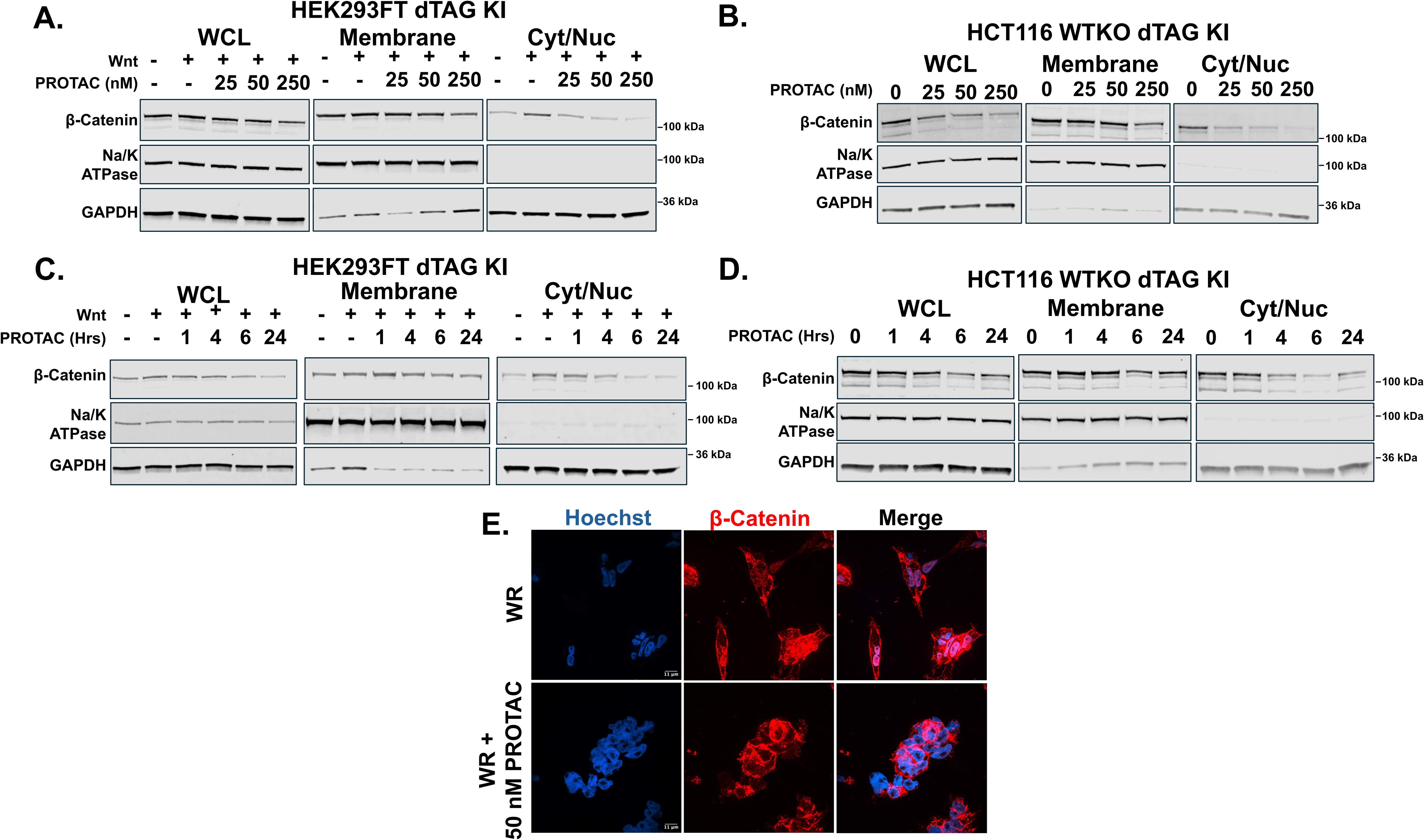
: dTAG^V^-1 exhibits increased activity for cytoplasmic/nuclear pool of β-catenin versus the membrane pool. (A and B) dTAG^V^-1 dose response membrane fractionation assays in HEK293FT and HCT116 WTKO cells. (A) HEK293FT dTAG KI cells were treated with 25 ng/mL Wnt3a for 4 h and increasing doses of dTAG^V^-1 (25, 50, and 250 nM) for 40 min. Membrane and cytoplasmic/nuclear fractions were immunoblotted for β-catenin, with Na/K ATPase and GAPDH as membrane and cytoplasmic markers, respectively. (B) As in (A), but in HCT116 WTKO cells without Wnt3a. (C and D) Time course membrane fractionation assays for dTAG^V^-1 in HEK293FT and HCT116 WTKO cells. (C) HEK293FT cells were treated with 25 ng/mL Wnt3a for 24 h and 3 nM dTAG^V^-1 for 1, 4, 6, and 24 h, and fractions were immunoblotted for β-catenin as in (A). (D) As in (C), but in HCT116 WTKO cells without Wnt3a. (E) HEK293FT dTAG KI immunofluorescence. HEK293FT dTAG cells were treated with 50 ng/mL Wnt3a, 25 ng/mL R-spondin 3, and 50 nM dTAG^V^-1 for 4 h, then fixed and stained for β-catenin by immunofluorescence. WR indicates treatment with 50ng/mL Wnt3a and 25ng/mL R-spondin 3. [11 μm scale bar] Immunoblots are representative images from three independent biological replicates. Immunofluorescence images are representative images from one biological replicate of three total independent experiments.

To assess whether dTAG^V^-1 retains selectivity for cytoplasmic/nuclear β-catenin at longer exposure times, we performed dTAG^V^-1 time course experiments in both HEK293FT dTAG KI and HCT116 WTKO dTAG KI cells (**Figure 3C-D, Supplemental Figure S3C-D**). Cells were treated with 3 nM of dTAG^V^-1 for 1, 4, 6, and 24 hours, and HEK293FT dTAG KI cells were also treated with recombinant Wnt3a for 24 hours. These time course experiments showed selective degradation of the cytoplasmic/nuclear pool at 4, 6, and 24 hours in both the HEK293FT and HCT116 WTKO cells (**Figure 3C-D, S3C-D**). A TOPFlash reporter assay in HEK293FT cells showed robust inhibition of Wnt-dependent transcription after treatment with 3 nM dTAG^V^-1 for 24 hours (**Supplemental Figure S4A**). Selectivity for cytoplasmic/nuclear β-catenin was also examined by immunofluorescence, which revealed robust degradation of cytoplasmic/nuclear β-catenin and maintenance of membrane-associated β-catenin in HEK293FT dTAG KI cells (**Figure 3E, Supplemental Figure S3E**). Taken together, these data demonstrate that dTAG^V^-1 selectively degrades cytoplasmic/nuclear β-catenin over membrane β-catenin and reduces Wnt transcriptional output.

Because the efficacy and selectivity of degradation can vary based on the E3 ligase complex recruited, we also tested whether our dTAG KI system responded to a Cereblon-recruiting dTAG PROTAC, dTAG47^90,101–103^. Treatment of HEK293FT dTAG KI cells with dTAG47 across a dose-response for four hours produced minimal protein degradation compared with a previously published WDR5-dTAG KI positive control line (**Supplemental Figure S5**)^101^. Importantly, in the absence of Wnt ligand, HEK293FT dTAG KI cells treated with dTAG^V^-1 showed minimal β-catenin degradation and no reduction in Wnt transcriptional output by TOPFlash (**Supplemental Figure S4B**). Colorectal cancer exhibits elevated Wnt signaling relative to healthy tissue^104^; these data suggest that β-catenin-targeting PROTACs may spare β-catenin in tissues with lower Wnt activity, supporting the possibility of therapeutic windows.

### dTAG^V^-1 retains selectivity in 3D spheroids and reduces colorectal cancer cell growth

To assess whether the β-catenin selectivity of dTAG^V^-1 was maintained in three dimensions, HEK293FT dTAG KI and HCT116 WTKO dTAG KI cells were grown as spheroids in 5% Matrigel for six days and then treated with DMSO or 1 μM dTAG^V^-1 for 24 hours, using a higher dose due to spheroid penetrance. Spheroids were subsequently labeled with the membrane marker CytoLiner and stained for β-catenin by immunofluorescence (**Figure 4A**, **4B**). Retention of this selectivity in spheroids supports the applicability of this approach in three-dimensional tissue.

**Figure 4.**
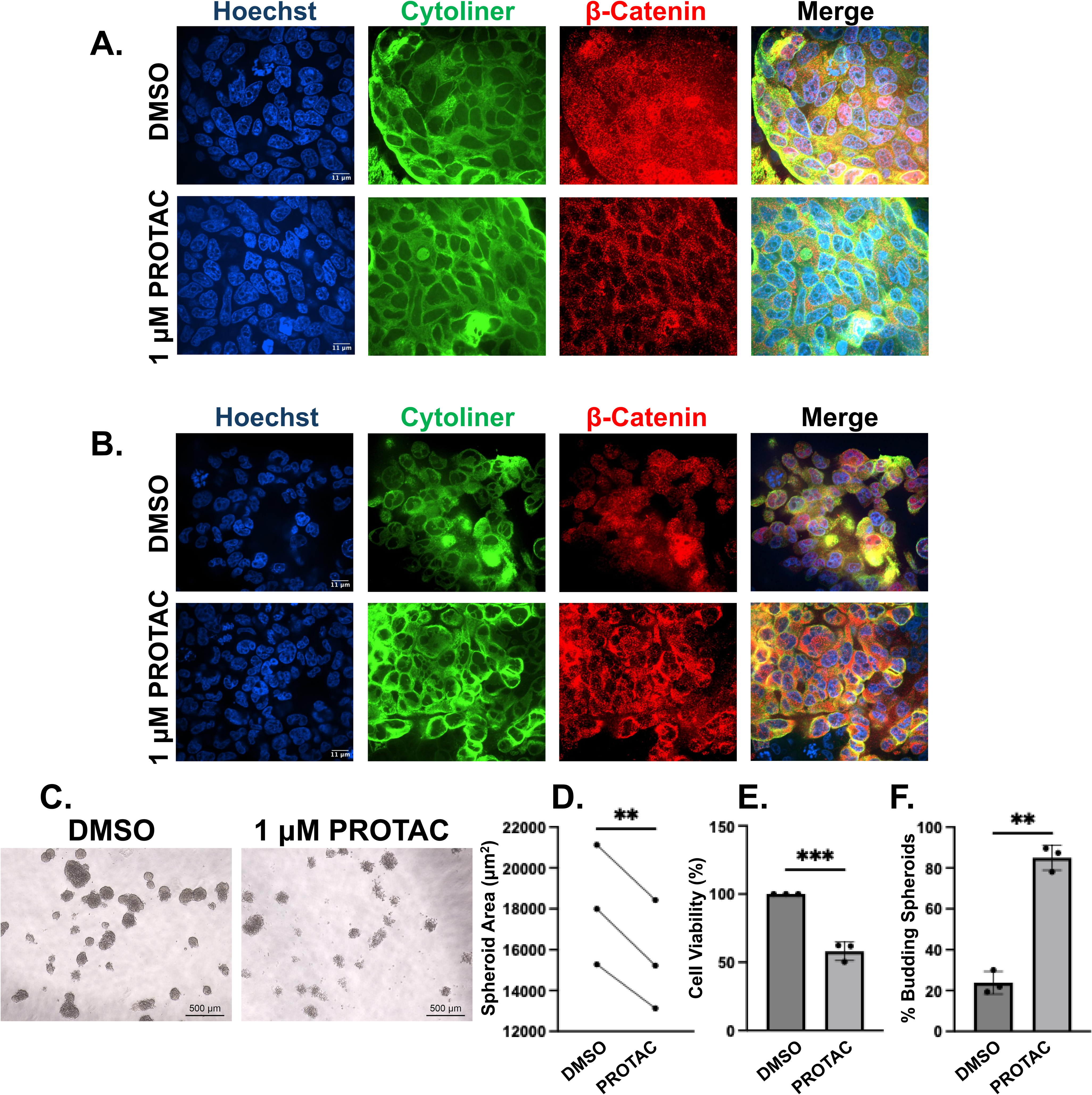
The dTAG^V^-1 PROTAC retains selectivity for cytoplasmic/nuclear β-catenin in 3D spheroid culture and reduces spheroid growth and viability. (A) HEK293FT dTAG KI spheroid PROTAC selectivity. Representative images of HEK293FT dTAG KI spheroids grown for 6 d and treated with 100 ng/mL Wnt3a, 25 ng/mL R-spondin 3, and either 1 μM dTAG^V^-1 or DMSO for 24 h, then fixed, labeled with CytoLiner, and stained for β-catenin by immunofluorescence. [11 μm scale bar] (B) HCT116 WTKO dTAG KI spheroid PROTAC selectivity. Representative images of HCT116 WTKO dTAG KI spheroids grown for 6 d and treated with 1 μM dTAG^V^-1 or DMSO for 24 h, then processed as in (A). [11 μm scale bar] (C) HCT116 WTKO PROTAC growth assay. Representative images of HCT116 WTKO dTAG KI spheroids grown for 1 wk and treated with DMSO or 1 μM dTAG^V^-1 every other day from seeding. [Scale bar 500 μm] (D) Quantification of spheroid area for three replicates of (C). (E) Quantification of cell viability by CellTiter-Glo for three replicates of (C). (F) Quantification of the percentage of spheroids with a budding morphology for three replicates of (C). Significance was assessed by a paired t-test (D and E), or an unpaired t-test (F). Representative spheroid images were obtained from one of three independent biological replicates.

To further assess the impact of the dTAG^V^-1 in a 3D disease model, HCT116 WTKO dTAG KI cells were grown as spheroids and treated with either DMSO or 1 μM dTAG^V^-1 every 48 hours for one week, after which spheroid area was measured as a readout of tumor growth. Following one week of treatments, dTAG^V^-1-treated spheroids were significantly smaller than the DMSO-treated spheroids (**Figure 4C**, **4D**), were significantly less viable (**Figure 4E**), and more frequently displayed a budding morphology (**Figure 4F**). Together, this impediment of growth and viability, combined with retention of selectivity in 3D, supports the therapeutic potential of β-catenin PROTACs.

### E-cadherin binding protects membrane-associated β-catenin

PROTACs have historically been more effective at degrading cytoplasmic proteins than membrane-localized proteins^84–86^. Although this selectivity has been attributed to steric hindrance at the membrane and the availability of PROTAC binding sites, the basis for this selectivity in the context of β-catenin degradation remains uncharacterized. Because elucidating why these PROTACs favor cytoplasmic/nuclear β-catenin may inform future drug development, we sought to determine the mechanism underlying dTAG^V^-1 selectivity.

The selectivity of dTAG^V^-1 for cytoplasmic β-catenin could arise from 1) membrane localization, as the protein-dense membrane may potentially sterically hinder the recruitment of large E3 ligase complexes and occlude the degron, 2) shielding of β-catenin by E-cadherin binding at the membrane, or 3) a combination of both. To determine how these factors contribute to the observed selectivity, we transiently overexpressed either a transmembrane-GFP control (TM), a membrane-tethered intracellular domain of E-cadherin (TME) or a non-membrane tethered intracellular domain of E-cadherin (ICD) in HEK293FT NC cells^92,105^, which lack N-cadherin and express very low levels of E-cadherin (**Figure 5A, Supplemental Figure S6**). These HEK293FT NC cells contained a dTAG-HA at the C-terminus of β-catenin, generated by the same CRISPR KI strategy used for the HEK293FT dTAG KI cell lines. Following overexpression, HEK293FT NC dTAG KI cells were treated with recombinant Wnt3a and dTAG^V^-1. Immunoblot of whole cell lysates showed that both membrane-tethered and non-membrane tethered E-cadherin ICD stabilized β-catenin in the presence of dTAG^V^-1 (**Figure 5A**). These data indicate that expression of the E-cadherin intracellular domain, whether membrane-tethered or soluble, can stabilize β-catenin in the presence of dTAG-V1, and that engagement by E-cadherin is sufficient to limit degradation. To further assess how complex-associated proteins affect dTAG^V^-1 selectivity, we repeated this E-cadherin fragment overexpression experiment with Axin, one of the major scaffold proteins of the β-catenin destruction complex. In contrast to E-cadherin, Axin overexpression did not prevent dTAG^V^-1-mediated degradation of β-catenin, indicating this stabilization mechanism is specific to the interaction with E-cadherin (**Figure 5B**).

**Figure 5.**
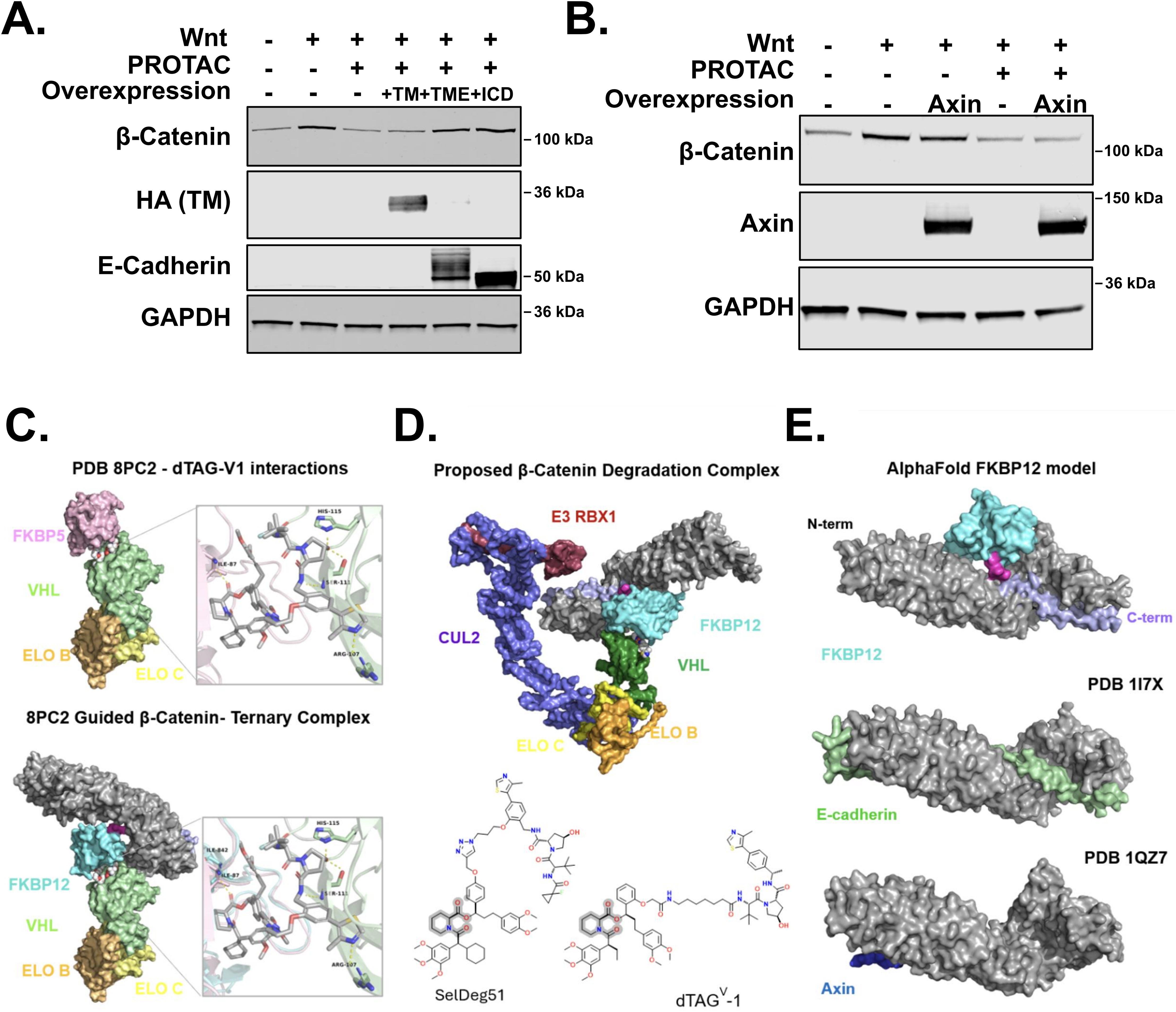
The E-cadherin intracellular domain, but not Axin, protects β-catenin from dTAG^V^-1. (A) E-cadherin overexpression assay. HEK293FT NC dTAG KI cells, which lack cadherins, were transiently transfected by calcium phosphate with 2.5 μg of CS2 control, a transmembrane-directed construct fused with GFP (TM), a transmembrane-directed construct fused with the E-cadherin intracellular domain (TME), or the soluble E-cadherin intracellular domain (ICD), then treated with 25 ng/mL Wnt3a for 4 h and 50 nM dTAG^V^-1 and immunoblotted for β-catenin. (B) Axin overexpression assay. As in (A), with Axin overexpression. (C) Experimental ternary complex structure containing the FKBP51 degrader SelDeg51 bound to FKBP51 and the VHL-Elongin B-Elongin C complex (PDB 8PC2, top) and the corresponding β-catenin-FKBP12(F36V)-PROTAC ternary-complex model generated by structural superposition (bottom). Insets highlight the degrader-binding interface. The crystallographic FKBP domain is shown in light pink and the aligned FKBP12(F36V) domain in cyan. (D) Proposed β-catenin degradation complex generated by alignment of the ternary-complex model with the reconstructed CRL2VHL ubiquitination assembly (PDB 8RWZ). Chemical structures of SelDeg51 and dTAG^V^-1 are shown for comparison. Rapamycin motif highlighted in gray. Immunoblots are representative of four independent experiments for the E-cadherin overexpression assay and three independent experiments for the Axin overexpression assay. (E) AlphaFold 3-predicted β-catenin-FKBP12(F36V)-HA model compared with crystal structures of β-catenin bound to E-cadherin (PDB 1I7X) and Axin (PDB 1QZ7). β-Catenin is shown in gray, FKBP12(F36V) in cyan, and the linker in magenta. The model suggests that the flexible C-terminal fusion can adopt conformations near established β-catenin interaction surfaces.

To explore the potential structural underpinnings of these interactions, we used AlphaFold to predict the structures of β-catenin-dTAG-HA with the ternary E3 ligase complex, E-cadherin, and Axin (**Figures 5C-E**). We first used this model to confirm potential degradation-competent geometries that facilitate dTAG^V^-1 binding, VHL recruitment, ubiquitination, and subsequent proteasomal degradation. The AlphaFold-derived β-catenin-FKBP12(F36V) model was superimposed onto the experimentally determined ternary complex structure PDB 8PC2, which contains the FKBP51 degrader SelDeg51 bound simultaneously to FKBP51 and the VHL-Elongin B-Elongin C complex (**Figure 5C**)^106^. Although the dTAG^V^-1 used in the present study is distinct from SelDeg51, both compounds share a rapamycin-derived FKBP-binding motif^87,106,107^ (**Supplemental Figure S7**), and utilize VHL recruitment to drive target degradation. Superposition of the FKBP12(F36V) domain onto the FKBP-binding component of the 8PC2 ternary complex generated a predicted β-catenin-PROTAC-VHL ternary complex that provides a plausible structural framework for VHL recruitment to the β-catenin-FKBP12(F36V) fusion. To further evaluate the structural context of degradation, the reconstructed CRL2VHL ubiquitination complex from PDB 8RWZ^108^ was aligned onto the VHL module of the ternary-complex model (**Figure 5D**). This generated an integrated representation of β-catenin positioned within the broader ubiquitination machinery while preserving the predicted VHL-recruitment geometry.

Experimental findings demonstrate that membrane-associated β-catenin is resistant to dTAG^V^-1-induced degradation despite the presence of the C-terminal FKBP12(F36V)-HA fusion. Structural analysis of the β-catenin-FKBP12(F36V) model predicted using AlphaFold 3^109^ suggests that the FKBP12(F36V) fusion domain can adopt conformations that position it near the canonical E-cadherin-binding groove. As shown in **Figure 5E**, the predicted location of the fusion module lies adjacent to the region occupied by E-cadherin in the β-catenin-E-cadherin crystal structure (PDB 1I7X). These data suggest that the flexible C-terminal fusion can potentially access regions adjacent to established β-catenin binding surfaces with E-cadherin. Notably, this conformation does not appear to overlap with the Axin-binding interface observed in the β-catenin-Axin crystal structure (PDB 1QZ7), consistent with the lack of protective effects upon Axin overexpression in **Figure 5B**, suggesting that positioning of the β-catenin-Axin interactions is unlikely to sterically interfere with the FKBP12(F36V) module. The resulting model provides a framework for investigating candidate ubiquitination landscapes and for guiding future structure-based mutagenesis studies aimed at identifying residues and surfaces that contribute to efficient β-catenin degradation. Overall, these models support a mechanism in which membrane-associated β-catenin remains accessible to PROTAC binding and VHL recruitment, but the structural constraints imposed by the adherens junction complex reduce the probability of the ternary complex formation.

## DISCUSSION

In this study, we used a C-terminal CRISPR knock-in of a dTAG-HA degron to test whether PROTAC-mediated degradation can distinguish the cytoplasmic/nuclear pool of β-catenin from the membrane-associated pool. We first established that the dTAG-HA tag was successfully incorporated at the C-terminus of β-catenin and did not alter β-catenin function or regulation. Using biochemical membrane fractionation, immunoblotting, and immunofluorescence, we then demonstrated reduction of Wnt target gene expression and selective degradation of cytoplasmic/nuclear β-catenin, with membrane-associated β-catenin spared even after 24 hours of treatment. Finally, we recapitulated previous findings that PROTAC-mediated degradation of β-catenin reduces colorectal cancer spheroid growth and viability^71–73^.

Since the discovery of the Wnt/β-catenin pathway’s role in cancer, a persistent concern in drug development has been the need to avoid targeting membrane-associated, cadherin-bound β-catenin. Only a few β-catenin targeting drug classes have shown to inhibit β-catenin signaling while sparing the membrane β-catenin pool^59,64,69,70^, the best characterized being the ubiquibodies described by Ye et al. (2026)^70^. Like PROTACs, ubiquibodies recruit an E3 ligase to a protein of interest to induce its degradation, but are biologic chimeras that fuse an E3 ligase to an antibody-like binding domain, rather than small synthetic molecule bearing two binding moieties^110–112^. This difference has practical consequences: PROTACs are much smaller and more readily cross the plasma membrane^112^, whereas the larger, protein-based ubiquibodies can be engineered to recognize specific conformations or mutation states^70^.

The ability of PROTACs to degrade proteins selectively based on subcellular location or complex assembly has been suggested by a growing literature^113–117^, but whether this extends to β-catenin was previously unknown. Because PROTACs have been shown to degrade β-catenin and inhibit colorectal cancer growth^71–73^, defining the selectivity of β-catenin targeting PROTACs is clinically relevant and may inform their further development. Our data indicate that both the membrane localization of β-catenin and its binding to E-cadherin, even in the cytoplasm, protect it from degradation by dTAG^V^-1. These results suggest that PROTAC selectivity can be governed by subcellular localization and by occlusion of the degron by binding partners. These findings add to the body of work describing how PROTACs can achieve subcellular-compartment selectivity, in part through steric hindrance and the complexed state of the target.

This study has several limitations. The dTAG system is a chemical-genetic proxy: dTAG^V^-1 engages the FKBP12^F36V^ tag on β-catenin rather than β-catenin directly, so our results establish that pool-selective degradation of β-catenin is achievable in principle but do not themselves identify a β-catenin-directed PROTAC. Because the degron was placed at the β-catenin C-terminus, where E-cadherin binds, the protection we observe may depend on the position of the recruited E3 ligase complex, and the generality of this effect will require degraders that engage β-catenin at other surfaces. In addition, we did not quantify how much of the spared membrane-associated β-catenin remains functional within adherens junctions, and future studies are needed to determine the extent to which junction function is preserved. Moreover, the 3D experiments were performed in a single colorectal cancer line (HCT116 WTKO), so generality across colorectal cancer lines remains untested, and we cannot rule out line-specific effects. Future work will be needed to confirm that this selectivity holds when targeting endogenous, untagged β-catenin and *in vivo*.

There are also limitations that should be considered when interpreting the 3D structural models. First, the relative orientation of the β-catenin C-terminal region and the FKBP12(F36V) fusion is derived from an AlphaFold 3 prediction and represents only one of many conformations that may be sampled by this highly flexible region (**Supplemental Figure S8**). Consistent with this interpretation, elevated predicted aligned error (PAE) values indicate substantial uncertainty in the relative positioning of the β-catenin core and the FKBP12(F36V) module. Second, the ternary-complex model was generated using PDB 8PC2, which contains the FKBP51 degrader SelDeg51 rather than dTAG^V^-1. Although both compounds share a rapamycin-derived FKBP-binding motif and recruit VHL, differences in linker composition and overall architecture mean that the model should be considered illustrative rather than predictive of a unique ternary-complex geometry. Finally, the integrated degradation assembly generated through superposition of PDB 8PC2 and PDB 8RWZ represents a static structural snapshot and does not account for the dynamic behavior of β-catenin, FKBP12(F36V), the degrader, or the CRL2VHL machinery. Despite these limitations, the model provides a useful framework for interpreting the differential susceptibility of cytosolic and membrane-associated β-catenin to targeted degradation and for guiding future mutagenesis and ubiquitination studies.

In conclusion, our findings demonstrate a PROTAC-based degrader can selectively degrade cytoplasmic/nuclear β-catenin while sparing the membrane-associated, cadherin-bound pool, offering a strategy to avoid on-target toxicity in the pursuit of Wnt/β-catenin–directed therapeutics, particularly in Wnt-driven colorectal cancer.

## METHODS

### Cell Lines and Plasmids

HEK293FT cells were acquired from ThermoFisher Scientific. HCT116 WTKO cells and HEK293T^NC^ cells were gifted to our lab from Dr. Bert Vogelstein (Johns Hopkins University)^118^ and Joshua Sanes (Harvard University)^92,105^, respectively. pcDNA3-hE-cadherin was obtained from Addgene (ID 45769) and previously described92. E-cadherin fragment plasmids were purchased from Gene Universal. β-catenin dTAG KI plasmids were purchased from Vector Builder.

### Cell Culture

Cells were incubated in a humidified environment with 5% CO2 at 37 degrees Celsius. HEK293FT and all HEK KI clones, both monolayer and spheroid, were cultured in DMEM with 10% FBS (ThermoFisher Scientific), 1% penicillin/streptomycin, and 100 ug/mL of Normocin (InvivoGen). Monolayer HCT116 WTKO and all monolayer HCT116 WTKO DTAG KI clones were cultured using McCoy’s 5A medium with DMEM with 10% FBS (ThermoFisher Scientific), 1% penicillin/streptomycin, and 100 ug/mL of normocin (InvivoGen). The HCT116 WTKO DTAG KI spheroids were cultured in DMEM with 10% FBS (ThermoFisher Scientific) and 1% penicillin/streptomycin. Recombinant Wnt3a was acquired from TIME Bioscience. Cells were treated and lysed at similar states of confluence for replicates of each experiment.

### Plasmids and Transfections

Overexpression transfections were conducted using calcium chloride phosphate^92^. Briefly, DNA plasmids and calcium chloride (6.1 uL of calcium chloride per 1 ug of DNA) were diluted in water and mixed via air bubbling with an equal volume of HBS (280mM NaCl, 10mM KCl, 1.5 mM Na2HPO4-2H2O, 12 mM Dextrose (D-Glucose), and 50 mM HEPES). The transfection mixture was then incubated at room temperature for five minutes. Following incubation, the transfection mixture was added dropwise to cells in a 1:10 dilution with media. After 24 hours of transfection treatment and confirmation of salt crystal bodies via brightfield microscopy, the media was replaced. Treatment and lysate collection were conducted an additional 24 hours after the media change. CRISPR guide and donor plasmid transfections were performed using lipofectamine (Invitrogen) in accordance with the Lipofectamine product protocol. Briefly, cells were plated in two 10 cm plates and grown to roughly 70% confluence. After reaching 70% confluence, cells were transfected with their respective CRISPR guide and donor plasmids. Eight ug of both donor and guide (for a total of 16 ug of plasmid DNA) were mixed with the P3000 reagent by pipetting. The DNA-P3000 solution was then mixed with an equal volume of Lipofectamine 3000 and incubated for 15 minutes. Following incubation, the transfection mix was added to the cells in a 1:10 dilution with media. 24 hours post transfection, the media was replaced. siRNA knockdown transfections were conducted using Dharmafect 1 using the manufacturer’s protocol (Horizon). For siRNA knockdown experiments, cells were transfected twice over the course of 48 hours (24 hours each) and cell lysate was collected and TOPFlash was performed after an additional 24 hours for a total of 72 hours. The following previously published siRNAs^99^ were used:

NT siRNA: 5’-CCUACGCCACCAAUUUGG -3’

hAxin1 siRNA 1: 5’-GCGUGGAGCCUCAGAAGUUUU -3’

hAxin1 siRNA 2: 5’-CCGAGGAGAAGCUGGAGGAUU -3’

### CRISPR KI Generation

HEK cell CRISPR generation was completed without the T2A ribosomal skipping site and mCherry integration. Single cells were sorted 24 hours post media change for GFP, which was present on the guide plasmid. Due to low KI efficiency rates in HCT116 WTKO cells, a T2A ribosomal skipping sequence followed by mCherry was added to the donor plasmid and cells were screened by mCherry, which indicated successful KI integration. Cells were single cell sorted for mCherry to identify those that received the KI donor to β-catenin. This mCherry KI method was also used for generating the HEK293T^NC^ dTAG KI cells in Figure 5. PCR amplification of the C-terminus and 3’ UTR of β-catenin was conducted to confirm the KI using Promega’s premade PCR mastermix. For HEK293FT, HEK293T^NC^, and HCT116 WTKO transfections, the following previously published sequences were used^94^:

*C-Terminus β-catenin KI guide:* TGACCTGTAAATCATCCTTT

*C-Terminus β-Catenin Forward PCR Primer:* TTTGCCTTCCTTCTTGCCTA

*C-Terminus β-Catenin Reverse PCR Primer:* CTCGACCAAAAAGGACCAGA

### Generation of STF Lines and the STF Reporter Assay

To generate Wnt transcriptional reporter lines, we used a <u>S</u>uper <u>T</u>OP<u>F</u>lash (STF) plasmid (7TFP, Addgene ID 24308) that included luciferase under transcriptional control of TCF/LEF as well as a puromycin resistance gene. STF virus was produced by transfecting HEK293FT cells (ThermoFisher Scientific) with Pax2, VSVG, and STF plasmids. To generate STF cell lines, cells underwent lentiviral transduction of the STF plasmid using the STF virus made from HEK293FT cells. To enhance viral transduction of cells, polybrene was added to the transduction media^119^. Cells were incubated with viral STF transduction media for 24 hours followed by media change and puromycin selection. Cells were treated with an acute dose of 1.5-5 ug/mL puromycin depending on rate of cell death for three days and then maintained at 1 ug/mL of puromycin. For STF reporter assays, cells were plated and treated for 24 hours to allow for luciferase accumulation. Following treatment, cells were treated with 1X passive lysis buffer (Promega E1941) for 15 minutes while shaking. Abundance of luciferase was then measured as a proxy for Wnt transcriptional activity by Steady-Glo (Promega E2510) on a 96 well plate reader. Steady-Glo luminescent values were normalized to viable cell number, which was measured by Cell-Titer Glo (Promega G9681). All TOPFlash experiments were conducted with three technical replicates per biological replicate and had at least three biological replicates.

### Cell Lysis and Immunoblotting

Tissue culture media was removed and cells were washed with 1X PBS. Following wash, cells were treated with non-denaturing lysis buffer (NDLB, 50 mM Tris-Cl (pH 7.5), 300 mM NaCl, 5 mM EDTA, 0.02% sodium azide, 1% Triton X-100) containing 1 mM PMSF and 1x PhosStop and incubated on ice for 15 minutes. After incubation with NDLB, cell lysate was collected. Lysate concentrations were normalized via Bradford assays and combined with 6x Laemmli buffer. Samples were loaded onto 4-12% SurePAGE Bis-Tris gels (GenScript) and run with 1X MOPS running buffer (GenScript). Protein was transferred onto nitrocellulose membranes using 1X Transfer buffer (10% of 10X Transfer buffer (3.02% Tris-base, 14.4% glycine), 20% methanol, and 70% DI water). Nitrocellulose membranes were then blocked with 5% milk in Tris Buffered Saline with 1% Tween-20 (TBS-T) for one hour followed by appropriate primary antibody incubation, with primary antibody dilutions ranging from 1:500-1:1,000 depending on the antibody, for either one hour at room temperature or overnight at 4 degrees Celsius. Secondary antibody was added for one hour at room temperature. Blots were imaged using the OdysseyCLx and were quantified using Empiria Studio 3.3.0.195 (LI-COR Biotech, LLC). All experiments were done in triplicate.

### Immunoprecipitation

HEK293 parental or dTAG knock-in cells plated in 10 cm dishes were transfected with 1.0 ug/mL of plasmid DNA using the calcium phosphate transfection method. 48 hours following transfection, cells were lysed with non-denaturing lysis buffer (NDLB) (50 mM Tris-Cl (pH 7.4), 300 mM NaCl, 5 mM EDTA, 1% Triton X-100) with 1 mM PMSF and PhosStop phosphatase inhibitor cocktail (Roche). Lysates were diluted to 1-2 mg/ml and incubated rotating overnight at 4°C with mouse IgG (Santa Cruz) or mouse anti-beta-catenin (Vanderbilt Antibody and Protein Research Core) antibody at a 1:250 dilution. Samples were then incubated with protein A/G magnetic beads (Santa Cruz) for an additional 2 hours at 4°C. Beads were washed 5x in NDLB, and samples were eluted by boiling at 95°C in 6x sample loading buffer for 10 minutes, followed by analysis by Western blot.

### Membrane Fractionation

Fractionation of membrane and cytoplasmic cell fractions was conducted by adapting a previously published protocol by Yamamoto et al^92,120^. For membrane fractionations, cells were lysed with 200uL of 0.1% Buffer A (50 mM Tris HCl, .5mM DTT, 1x PhoSTOP, 1mM PMSF, and .1% NP-40). After lysis, cells were homogenized using a handheld pestle homogenizer (BioSpec). Following homogenization, DNA was sheared by passing lysate through a 23-gauge needle. Lysate was then vortexed on a tabletop vortex machine for 10 seconds. A 30 uL aliquot of cell lysate was taken at this stage as the input sample and mixed with 30 uL of 2X RIPA. Cell lysate was then centrifuged at 200xg and 4°C for 1 minute to pellet initial cell debris. The supernatant, including both membrane and cytoplasmic/nuclear protein, was collected. The pellet was then resuspended in 90 uL of .1% Buffer A with the pestle homogenizer and centrifuged again at 200xg for one minute to extract additional membrane protein. Once the supernatant of this second spin was collected, samples were then centrifuged at 800xg for ten minutes to separate membrane (pellet) from cytoplasmic/nuclear protein (supernatant). After separation of these two fractions, the membrane pellet was resuspended with 90 uL of 0.1% Buffer A and re-centrifuged at 800xg for ten minutes to wash out additional cytoplasmic protein from the pellet. The washed membrane pellet was then resuspended in 1% Buffer A and incubated at 4°C for one hour with tapping on the microcentrifuge every ten minutes to promote solubilization of the membrane protein. All fractions were then centrifuged at 12,000xg for 20 minutes to pellet any additional cell debris.

### Monolayer Immunofluorescence

Cover slips were coated with poly-D-lysine (Gibco), plated with cells, and appropriately treated. Media was aspirated and cells were washed with 1X PBS. Cells were then fixed with 3.7% formaldehyde and washed again with 1X PBS. Following these washes, the cells were then incubated with 0.5% TBS-Triton X (TBS-Tx) and then washed with 0.1% TBS-Tx on a rocker. Cells were then blocked in Abdil (TBS with .1% Triton X, 1% sodium azide, and 2% BSA) for thirty minutes. Primary antibody (Rabbit anti-β-Catenin (D10A8): Cell Signaling Technology) was added to Abdil blocking solution at a 1:100 dilution and incubated at 4°C overnight. The cells were then washed with 0.1% TBS-Tx, incubated with secondary antibody (Alexa 647 Goat anti-Rabbit (4414S): Cell Signaling Technology) and Hoechst (Invitrogen 33342) both diluted 1:1000 in Abdil, washed again with TBS-Tx and then mounted using prolong gold. Slides were then imaged on a Nikon W1 Spinning Disk Confocal with a 100X Plan Apo 1.49 NA Oil objective and a Prime 95B CMOS camera.

### 3D Spheroid Culture

HCT116 WTKO dTAG KI cells were seeded in a 24-well ultra-low attachment plate (Corning 3473) with 5% Matrigel in complete DMEM media with 10% FBS. Cells were plated at 1000 cells/well in 550-μL of complete DMEM media/Matrigel as previously described^121,122^. For spheroid growth studies and morphology analysis, cells were seeded with DMSO or 1 μM PROTAC in the complete DMEM/Matrigel mix, and then treated dropwise with 100μL of media with either DMSO or 1 μM PROTAC in fresh complete DMEM/Matrigel every 48 hours for one week. Spheroids were then imaged on a Leica DMi1 inverted microscope with 4x objective and analyzed in ImageJ 1.54g. Spheroids were analyzed for spheroid size (area) and budding percent of total spheroids. Budding was measured as a binary variable (yes, indicating the presence of budding, or no, indicating its absence) for each spheroid. After imaging, spheroid cell viability was assessed via CellTiter-Glo 3D assay (Promega G9682) performed according to the manufacturer’s protocol, with luminescence quantified on a FLUOstar OPTIMA (BMG LabTech) plate reader.

### 3D Immunofluorescence

HEK293FT dTAG KI and HCT116 WTKO dTAG KI cells were seeded in a 24-well ultra-low attachment plate (Corning 3473) with 5% Matrigel in complete DMEM media with 10% FBS. Cells were plated at 1000 cells/well in 550μL of complete DMEM media/Matrigel. Spheroids were then incubated for six days, then treated dropwise with 550μL with either DMSO or a final concentration of 1 μM PROTAC in fresh complete DMEM/Matrigel for 24 hours. The HEK293FT DTAG KI spheroids were also treated with 100 ng/mL Wnt3a and 25 ng/mL R-spondin 3 at this time. Cells were then fixed, permeabilized, blocked with 2% fish gelatin (Biotium 22011) in PBS, and then dyed with Cytoliner-488 (Biotium 30132-T) according to the manufacturer’s protocol. Post-dyeing, spheroids were then stained with 1:400 mouse anti-β-catenin primary antibody (Vanderbilt Antibody and Protein Research Core) in 2% fish gelatin overnight, then washed three times with PBS, then stained with 1:1000 goat anti-mouse secondary antibody (Invitrogen A32728) in PBS for three hours at room temperature. For the last 20 minutes of secondary staining, 1:1000 Hoechst (Invitrogen H1399) was added. Spheroids were then washed three times with PBS and mounted on a slide in PBS with a coverslip sealed with clear nail polish. Slides were then imaged on a Nikon W1 Spinning Disk Confocal with a 100X Plan Apo 1.49 NA Oil objective and a Prime 95B CMOS camera.

### Antibodies

#### Primary Antibodies

Mouse Anti-β-Catenin (1:1000 Immunoblotting, 1:100 IF): Vanderbilt Antibody and Protein Research Core

Rabbit anti-β-Catenin (D10A8) (1:100): Cell Signaling Technology (CST)

Mouse anti-Tubulin (1:5000): Vanderbilt Antibody and Protein Research Core

Mouse anti-GAPDH (60004-1-1g) (1:10000): Proteintech

Rabbit anti-Na/K ATPase alpha1 (D4Y7E) (1:1000): Cell Signaling Technology (CST)

Rabbit anti-E-cadherin (24E10) (1:1000): Cell Signaling Technology (CST)

Rabbit anti-Axin (C76H11) (1:1000): Cell Signaling Technology (CST)

Rabbit anti-HA (C29F4) (1:1000): Cell Signaling Technology (CST)

Mouse anti-Myc (1:1000): Vanderbilt Antibody and Protein Research Core

Rabbit anti-Myc (1:1000): Cell Signaling Technology (CST)

Mouse IgG (sc-2025) (1:1000): Santa Cruz

#### Secondary Antibodies

VRDye 490 Donkey anti-Rabbit (926-49013) (1:10000): LICORbio

VRDye 490 Donkey anti-Mouse (926-49012) (1:10000): LICORbio

IRDye 680CW Goat anti-Mouse IgG (926-68070) (1:10000): LICORbio

IRDye 800CW Goat anti-Rabbit IgG (926-32211) (1:10000): LICORbio

IRDye 800CW Donkey anti-Mouse IgG (926-32210) (1:10000): LICORbio

Alexa 488 Goat anti-Mouse (4408S) (1:1000): Cell Signaling Technology (CST)

Alexa 488 Goat anti-Rabbit (4412S) (1:1000): Cell Signaling Technology (CST)

Alexa 647 Goat anti-Mouse (4410S) (1:1000): Cell Signaling Technology (CST)

Alexa 647 Goat anti-Rabbit (4414S) (1:1000): Cell Signaling Technology (CST)

Alexa 647 Goat anti-Mouse (A32728TR) (1:1000): Invitrogen

Alexa Fluor 790 IgG Fraction Monoclonal Mouse Anti-Rabbit IgG, light chain specific (1:10000): Jackson ImmunoResearch

### RNA isolation and RT-qPCR

HEK293FT dTAG KI and HCT116 WTKO dTAG KI cells were treated -/+ 50ng/mL recombinant Wnt3a and -/+ dTAG^V^-1 PROTAC for eight hours. Total RNA was then isolated using the RNAeasy RNA extraction kit (Qiagen) with treatment of RNAse-Free DNase (Qiagen, 79254). The iScript cDNA synthesis Kit (Bio-Rad 1708891) was used to reverse transcribe RNA to cDNA. Following cDNA generation, TaqMan Fast Advanced Master Mix (Applied Biosystems 4444554) and TaqMan qPCR probes (Life Technologies, Axin2: Hs00610344_m1, SP5: Hs01370227_mH, and CCND1: Hs00765553_m1, GUSB: Hs00939627_m1) were used to amplify cDNA of interest according to manufacturing protocols. All qPCR experiments were analyzed on a CFX96 Real-Time PCR system (Bio-Rad) and performed in technical and biological triplicate.

### Alpha Fold Structural Model

The β-catenin-FKBP12(F36V)-HA fusion sequence was submitted to the AlphaFold 3 Server, and the highest-ranked prediction (Model 0) was selected for analysis. Model confidence was assessed using residue-level confidence scores (pLDDT) and predicted aligned error (PAE) values. The AlphaFold model was aligned to crystal structures of β-catenin bound to E-cadherin (PDB 1I7X) and Axin (PDB 1QZ7) using the Armadillo-repeat domain as the reference region. To model degrader-mediated recruitment, the FKBP12(F36V) domain was superimposed onto the FKBP-binding component of the ternary complex structure PDB 8PC2, which contains the FKBP51 degrader SelDeg51 bound simultaneously to FKBP51 and the VHL-Elongin B-Elongin C complex. Because dTAG^V^-1 shares a common VHL-recruiting architecture with SelDeg51, the crystallographically observed VHL-binding orientation in PDB 8PC2 was used as a structural template for model generation. This procedure generated a predicted β-catenin-PROTAC-VHL complex while preserving the experimentally observed VHL-binding mode. The reconstructed CRL2VHL ubiquitination assembly (PDB 8RWZ) was subsequently aligned onto the VHL module of the ternary-complex model to generate an integrated representation of the degradation machinery surrounding β-catenin. The resulting assembly was used qualitatively to evaluate candidate ubiquitination landscapes and degradation-competent geometries. Structural alignments, visualization, and figure preparation were performed using PyMOL version 3.2 (Schrödinger, LLC).

### Statistics

Each experiment was completed with at least three independent biological replicates. Conditions were normalized to the average of select control conditions for each experiment, normalizing to a value of one. All experiments were graphed and statistically analyzed using Prism Version 11.0.2 (GraphPad Software, Inc.). Statistical analysis was performed using either a paired t-test, a two-tailed, unpaired, Welch’s t-test, or a one-way ANOVA with a follow-up Dunnett’s test or Tukey’s test, depending on whether the experiment contained greater than two conditions. A value of p<0.05 was considered statistically significant for all experiments. \**p* < 0.05, \*\**p* < 0.01, \*\*\**p* < 0.001, \*\*\*\**p* < 0.0001.

## ACKNOWLEDGEMENT

We thank all members of the Lee laboratory for their insightful advice and discussion regarding this work. In addition, we thank the lab of Vivian Gama at Vanderbilt for training and providing use of their confocal Nikon microscope. We also thank the laboratories of Dr. Bert Vogelstein (Johns Hopkins University) and Joshua Sanes (Harvard University) for kindly gifting us the HCT116 WTKO and HEK293FT cell lines, respectively.

## FUNDING

This work was supported by National Institutes of Health (NIH) grants: T32GM007347 to the Vanderbilt MSTP and 1F30CA310119-01A1 to J.B.T.; T32ES007028 and TL1TR002244 to K.P.C.; R35GM122516 and P50CA236733 to E.L.; R01CA219189 to D.J.R.; R35GM136233 to Y.A.; R01CA281002 to D.J.R., E.L. and Y.A.; and R35GM147128 and R01DK137411 to C.A.T. Support also came from an Edwin H. Richard and Elizabeth Richard von Matsch Endowed Chair in Experimental Therapeutics and JPMorgan Private Bank to D.J.R. and an Annie Mary Lyle Endowed Chair to E.L.

## AUTHOR CONTRIBUTIONS

J.B.T., K.P.C., G.O., L.F., M.W., A.S., A.L., A.M., L.S., B.H., S.B., D.C., C.A.T., D.J.R., Y.A., and E.L. designed, performed, and analyzed the cultured cell and biochemical experiments. J.B.T., K.P.C., S.B., and E.L. designed, performed, and analyzed organoid experiments. J.B.T., K.P.C., B.H., and E.L. generated the original manuscript draft. All authors edited this manuscript.

## DECLARATION OF INTERESTS

E.L. and D.J.R. are co-founders of StemSynergy Therapeutics, Inc., a company that seeks to develop inhibitors of major signaling pathways, including the Wnt pathway, for the treatment of cancer. E.L. and D.J.R. are co-founders of Palingenix Therapeutics, a company that seeks to develop therapeutics for tissue regeneration using inhibitors of developmental signaling pathways, including the Wnt pathway. C.A.T. is a co-founder of Branch Therapeutics, a company developing Wnt pathway inhibitors, and ProxyBio, which uses patient-derived organoids and AI to predict cancer drug response.

## Supplemental Figure Legends

**Supplemental Figure S1. Extended dTAG KI clone screening and Figure 1A,1B immunoblot quantification.** (A) Extended panel of untreated HEK293FT clones, each run once and analyzed by β-catenin and anti-HA immunoblotting to determine dTAG KI integration. Clones in Figure 1A: no-KI clone = clone 17, partial KI 1 = clone 35, full KI = clone 11. Extended HCT116 WTKO screening is not included, as all clones were sorted for KI integration, with further validation on individual lines. (B) Quantification of the immunoblots in Figure 1A and 1B. (C) Additional dTAG KI clone screening with quantification in (D). Significance was assessed by a one-way ANOVA with Dunnett’s test relative to the +Wnt condition (HEK293FT cells) or the DMSO vehicle condition (HCT116 WTKO cells). p < 0.05 was considered significant. 3 (independent experiments) for the quantification in (B), (C), and (D). [*p < 0.05, **p < 0.01, ***p < 0.001, ****p < 0.0001].

**Supplemental Figure S2. Quantification of E-cadherin and Axin co-immunoprecipitations.** E-cadherin and Axin levels in the immunoprecipitate were normalized to amount of β-catenin immunoprecipiated, followed by normalization to levels of protein overexpressed relative to Tubulin loading control. E-cadherin and Axin levels were quantified from three and four independent replicates, respectively, using a two-tailed, unpaired, Welch’s t-test. [*p < 0.05, **p < 0.01, ***p < 0.001, ****p < 0.0001].

**Supplemental Figure S3: Immunoblot quantification from dose response and time course membrane fractionations.** Quantification of HEK293FT dTAG KI dose response (A) and time course (C) as well as HCT116 WTKO dTAG KI dose response (B) and time course (D). Statistical analysis was performed using a one-way ANOVA with a follow-up Dunnett’s test (+Wnt as control in HEK293FT cells and DMSO Vehicle as control in HCT116 WTKO cells) when analyzing within a fraction and a one-way ANOVA followed by Tukey’s multiple comparison of the means when analyzing between fractions. (E) DMSO only condition from immunofluorescence experiment shown in main figure 3E, demonstrating a lack of cytoplasmic/nuclear staining (E). WR indicates treatment with 50ng/mL Wnt3a and 25ng/mL R-spondin 3. [Scale bar 11 μm] A value of p<0.05 was considered statistically significant for all experiments. 3 independent experiments for the quantification of (A)-(D). [*p < 0.05, **p < 0.01, ***p < 0.001, ****p < 0.0001].

**Supplemental Figure S4: Additional dTAG^V^-1 PROTAC assays in the HEK293FT dTAG KI line.** (A) 24-hour treatment of HEK293FT dTAG KI with 3 nM, 25 nM, and 50 nM of PROTAC in the presence of 25 ng/mL of Wnt3a followed by immunoblotting and a Wnt transcriptional reporter assay. These data demonstrate dose-dependent degradation of β-catenin and reduction in TOPFlash. (B) Repeat of HEK293FT dTAG KI line original screen from Figure 1A, except in the absence of Wnt. Cells were treated with PROTAC for 24 hours (TOPFlash) and 40 minutes (immunoblot), demonstrating less β-catenin degradation and no change in TOPFlash in the absence of Wnt3a. 3 independent experiments for the quantification of the immunoblot in (A) and three technical replicates from one of three independent biological replicates for TOPFlashes in (A) and (B). [*p < 0.05, **p < 0.01, ***p < 0.001, ****p < 0.0001].

**Supplemental Figure S5: Cereblon-based dTAG PROTAC dTAG 47 did not robustly degrade β-catenin in HEK293FT dTAG KI cells.** (A) Dose response membrane fractionation of HEK293FT dTAG KI cells treated with 4 hours of 25 ng/mL Wnt in concert with 4 hours of increasing doses of PROTAC. Neither membrane nor cytoplasmic/nuclear fractions demonstrated clear degradation of β-catenin. (B) Immunoblot quantification from dTAG 47 dose response membrane fractionation in A. Statistical analysis used was a one-way ANOVA with a follow up Dunnett’s comparison to the +Wnt condition. (C) dTAG47 assay in a previously published WDR5-dTAG cell line, showing substantial degradation of WDR5-dTAG after 4-hour treatment with dTAG47 PROTAC. Statistical analysis done using a two-tailed, unpaired, Welch’s t-test. 3 independent experiments for the quantification in (B) and (C). [*p < 0.05, **p < 0.01, ***p < 0.001, ****p < 0.0001].

**Supplemental Figure S6: E-cadherin fragment overexpression plasmid localization and Figure 5 Blot Quantification.** A: CS2 control, the transmembrane-directed construct fused with GFP control (TM), transmembrane-directed construct fused with the E-cadherin intracellular domain (TME), and the soluble E-cadherin intracellular domain via transient calcium phosphate overexpression (ICD) were overexpressed in NC dTAG KI cells. Following overexpression, cells were lysed and membrane and cytoplasmic/nuclear compartments were separated. Each compartment was probed for HA (TM), E-cadherin ICD (TME, ICD), Na/K ATPase, and GAPDH, demonstrating expected predominantly membrane localization for TM and TME as well as cytoplasmic localization for ICD. B: Blot Quantification for both E-cadherin fragment overexpression and axin overexpression assays. [*p < 0.05, **p < 0.01, ***p < 0.001, ****p < 0.0001]. 4 and 3 independent experiments for the quantification of the E-cadherin overexpression assay and the Axin overexpression assay, respectively, in (B) using one-way ANOVA followed by Tukey’s test.

**Supplemental Figure S7: Structural Representation of Rapamycin, SelDeg51 and dTAG^V^-1.** Rapamycin binds a conserved FKBP pocket, anchoring deeply into this hydrophobic cavity via conserved hydrogen bonds (such as with Asp37 and Ile56 in FKBP12). The binding motif is highlighted in gray in the three structures.

**Supplemental Figure S8. Confidence assessment of the AlphaFold 3 prediction of the β-catenin-FKBP12(F36V)-HA fusion protein.** (A) Highest-ranked AlphaFold 3 model (Model 0; pTM = 0.68) colored according to residue-level confidence scores (pLDDT; orange, 0–50; yellow, 50–70; cyan, 70–90; blue, 90–100). The construct consists of β-catenin (residues 1–781), a linker (residues 782–787), FKBP12(F36V) (residues 788–895), and a C-terminal 2×HA tag (residues 896–915). The β-catenin Armadillo-repeat core and FKBP12(F36V) domain are predicted with high confidence, whereas the linker and terminal regions display lower confidence, consistent with increased conformational flexibility. (B) Predicted aligned error (PAE) matrix of the same model. Elevated inter-domain PAE values indicate uncertainty in the relative positioning of the FKBP12(F36V) module and the β-catenin core, supporting a model in which the C-terminal fusion remains conformationally flexible relative to the structured β-catenin Armadillo-repeat domain. For clarity of presentation, extended flexible loop regions predicted with low confidence were omitted from the structural representation shown in Figure 5. The omitted regions were not considered in the structural interpretations presented in this study.

