## Supplemental Figures for "Binding-partner occlusion by the E-cadherin intracellular domain shields β-catenin from degron-directed degradation"

### Slide 1
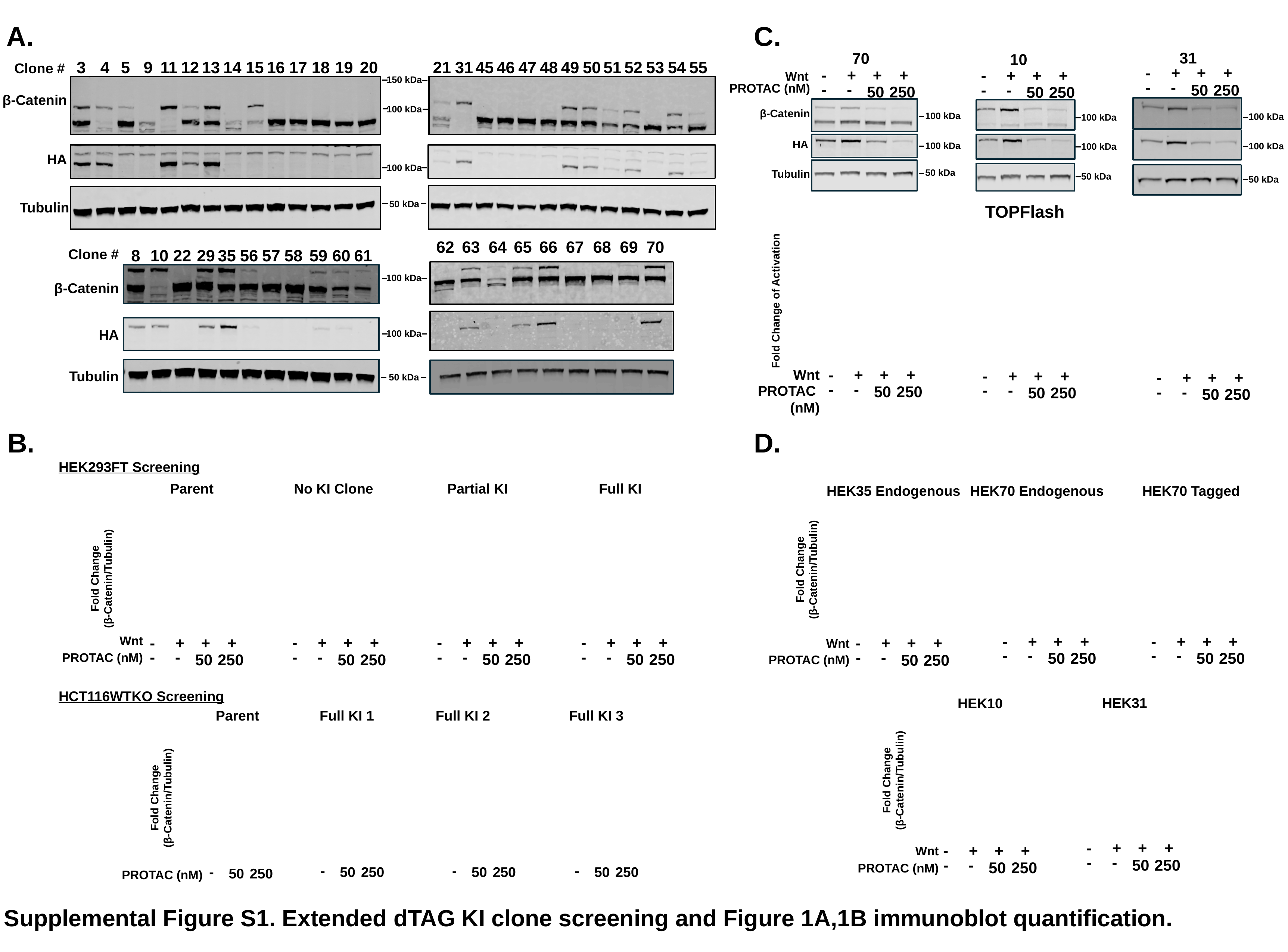

A.
C.
31
70
10
3
4
5
9
11
12
13
14
15
16
17
18
19
20
21
31
45
46
47
48
49
50
51
52
53
54
55
Clone #
-
+
+
+
-
+
+
+
-
+
+
+
Wnt
150 kDa
-
-
-
-
50
250
-
-
PROTAC (nM)
50
250
50
250
β-Catenin
100 kDa
β-Catenin
100 kDa
100 kDa
100 kDa
HA
100 kDa
100 kDa
100 kDa
HA
100 kDa
50 kDa
Tubulin
50 kDa
50 kDa
50 kDa
Tubulin
TOPFlash
62
63
64
65
66
67
68
69
70
Clone #
8
10
22
29
35
56
57
58
59
60
61
100 kDa
β-Catenin
Fold Change of Activation
HA
100 kDa
-
+
+
+
-
+
+
+
Wnt
Tubulin
-
+
+
+
50 kDa
-
-
-
-
50
250
PROTAC
(nM)
-
-
50
250
50
250
B.
D.
HEK293FT Screening
Parent
No KI Clone
Partial KI
Full KI
HEK35 Endogenous
HEK70 Endogenous
HEK70 Tagged
Fold Change
(β-Catenin/Tubulin)
Fold Change
(β-Catenin/Tubulin)
-
+
+
+
-
+
+
+
Wnt
-
+
+
+
-
+
+
+
-
+
+
+
-
+
+
+
-
+
+
+
Wnt
-
-
-
-
-
-
-
-
-
-
-
-
-
-
50
250
50
250
50
250
50
250
PROTAC (nM)
50
250
50
250
50
250
PROTAC (nM)
HCT116WTKO Screening
HEK31
HEK10
Parent
Full KI 1
Full KI 2
Full KI 3
Fold Change
(β-Catenin/Tubulin)
Fold Change
(β-Catenin/Tubulin)
-
+
+
+
-
+
+
+
Wnt
-
-
50
250
-
-
50
250
PROTAC (nM)
-
-
-
50
250
50
250
50
250
-
50
250
PROTAC (nM)
Supplemental Figure S1. Extended dTAG KI clone screening and Figure 1A,1B immunoblot quantification.

### Slide 2
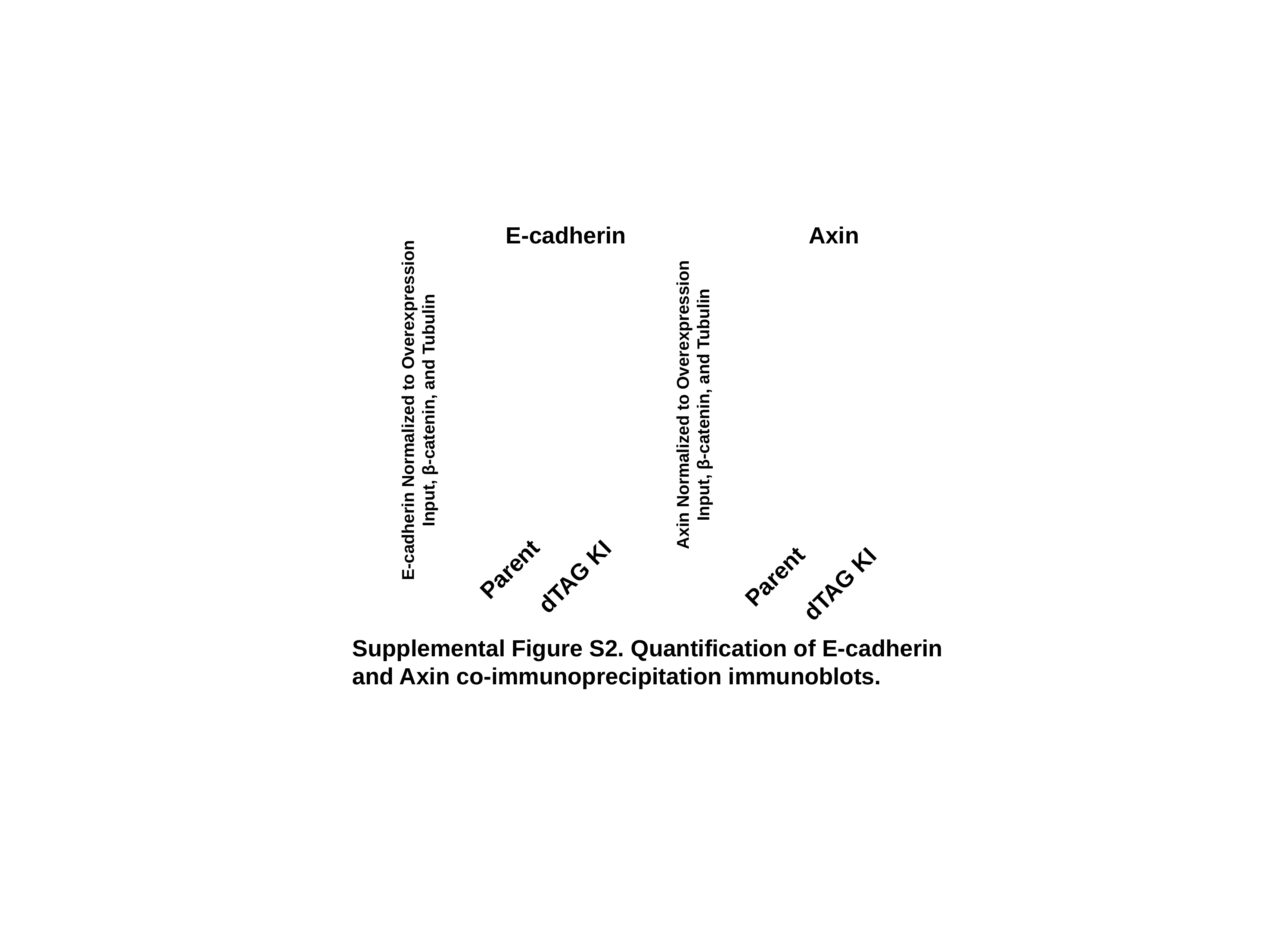

E-cadherin
Axin
Axin Normalized to Overexpression Input, β-catenin, and Tubulin
E-cadherin Normalized to Overexpression Input, β-catenin, and Tubulin
Parent
Parent
dTAG KI
dTAG KI
Supplemental Figure S2. Quantification of E-cadherin and Axin co-immunoprecipitation immunoblots.

### Slide 3
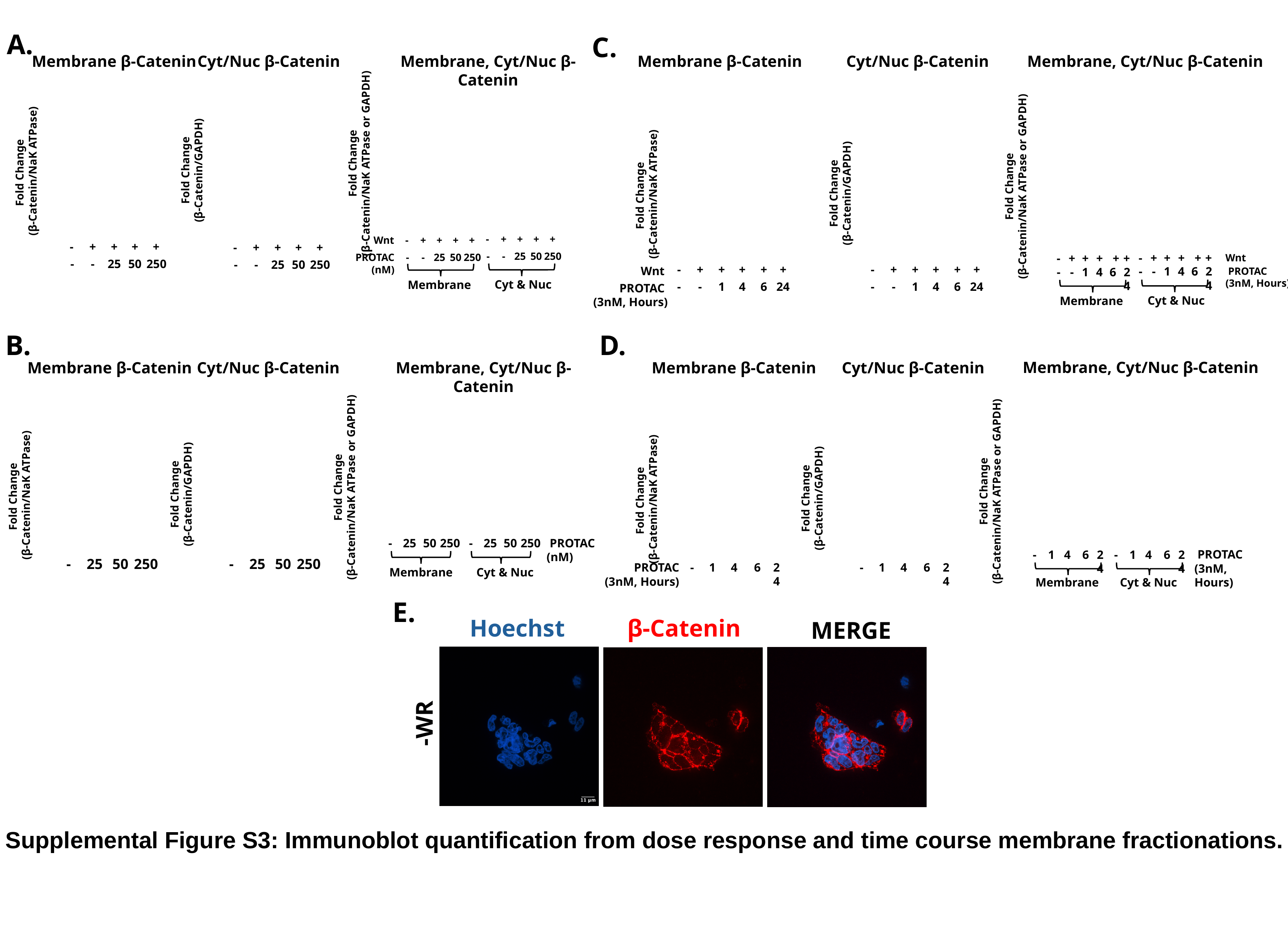

A.
C.
Membrane β-Catenin
Cyt/Nuc β-Catenin
Membrane, Cyt/Nuc β-Catenin
Membrane β-Catenin
Cyt/Nuc β-Catenin
Membrane, Cyt/Nuc β-Catenin
Fold Change
(β-Catenin/NaK ATPase or GAPDH)
Fold Change
(β-Catenin/GAPDH)
Fold Change
(β-Catenin/NaK ATPase)
Fold Change
(β-Catenin/NaK ATPase or GAPDH)
Fold Change
(β-Catenin/GAPDH)
Fold Change
(β-Catenin/NaK ATPase)
-
+
+
+
+
Wnt
-
+
+
+
+
-
+
+
+
+
-
+
+
+
+
-
-
25
50
250
-
+
+
+
+
+
 PROTAC (nM)
-
-
25
50
250
-
+
+
+
+
+
Wnt
-
-
25
50
250
-
-
25
50
250
-
+
+
+
+
+
-
+
+
+
+
+
Wnt
-
-
1
4
6
24
-
-
1
4
6
24
 PROTAC (3nM, Hours)
Cyt & Nuc
Membrane
-
-
-
1
4
6
24
-
1
4
6
24
 PROTAC
(3nM, Hours)
Cyt & Nuc
Membrane
B.
D.
Membrane β-Catenin
Cyt/Nuc β-Catenin
Membrane, Cyt/Nuc β-Catenin
Membrane β-Catenin
Cyt/Nuc β-Catenin
Membrane, Cyt/Nuc β-Catenin
Fold Change
(β-Catenin/NaK ATPase or GAPDH)
Fold Change
(β-Catenin/NaK ATPase or GAPDH)
Fold Change
(β-Catenin/GAPDH)
Fold Change
(β-Catenin/NaK ATPase)
Fold Change
(β-Catenin/GAPDH)
Fold Change
(β-Catenin/NaK ATPase)
 PROTAC
(nM)
-
25
50
250
-
25
50
250
 PROTAC (3nM, Hours)
-
1
4
6
24
-
1
4
6
24
-
25
50
250
-
25
50
250
 PROTAC
(3nM, Hours)
-
1
4
6
24
-
1
4
6
24
Membrane
Cyt & Nuc
Membrane
Cyt & Nuc
E.
Hoechst
β-Catenin
MERGE
-WR
Supplemental Figure S3: Immunoblot quantification from dose response and time course membrane fractionations.

### Slide 4
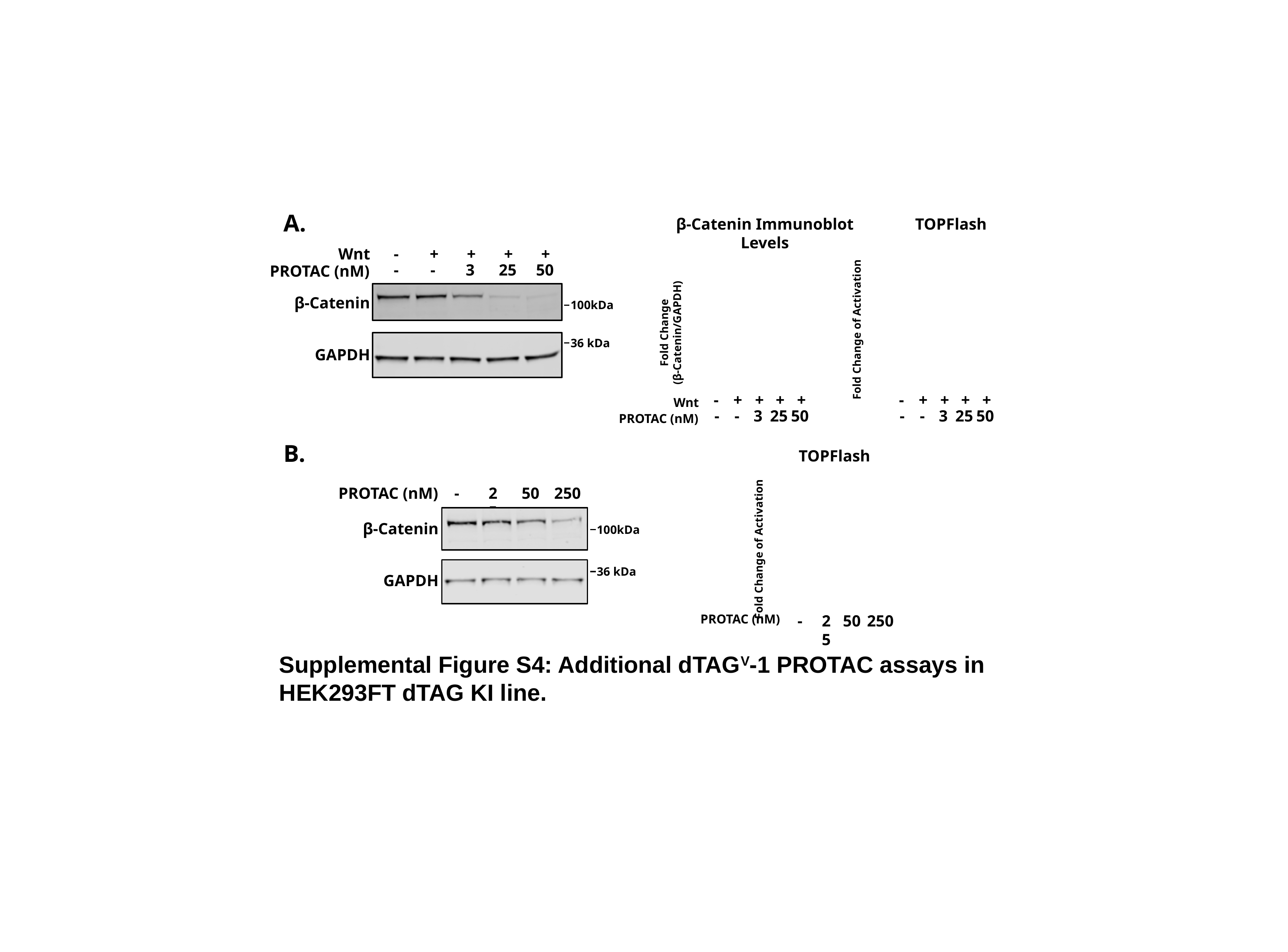

A.
β-Catenin Immunoblot Levels
TOPFlash
-
+
+
+
+
Wnt
-
-
3
25
50
PROTAC (nM)
β-Catenin
100kDa
Fold Change
(β-Catenin/GAPDH)
Fold Change of Activation
36 kDa
GAPDH
-
+
+
+
+
-
+
+
+
+
Wnt
-
-
3
25
50
-
-
3
25
50
PROTAC (nM)
B.
TOPFlash
PROTAC (nM)
-
25
50
250
β-Catenin
100kDa
Fold Change of Activation
36 kDa
GAPDH
-
25
50
250
PROTAC (nM)
Supplemental Figure S4: Additional dTAG^V^-1 PROTAC assays in HEK293FT dTAG KI line.

### Slide 5
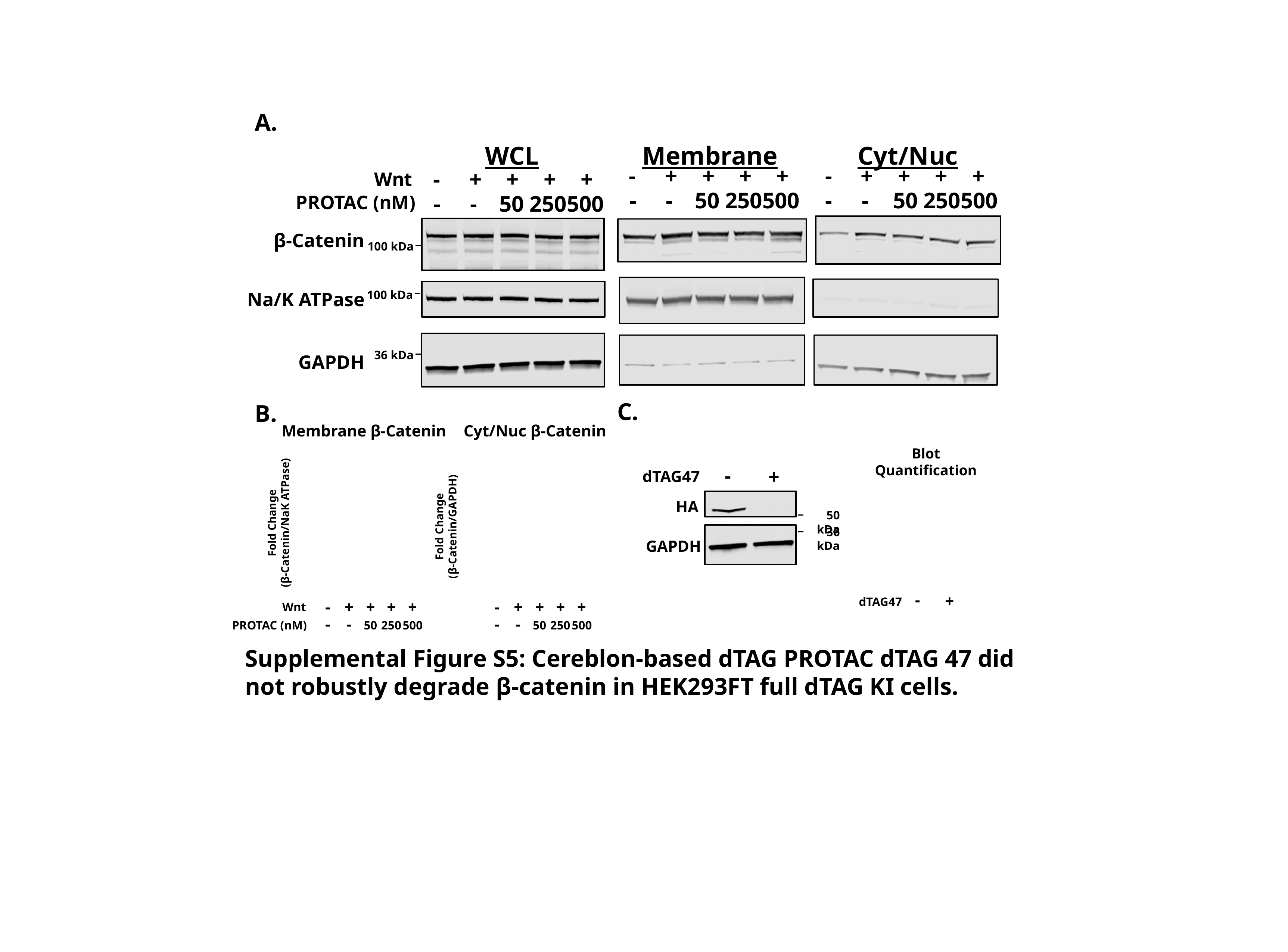

A.
WCL
Membrane
Cyt/Nuc
-
+
+
+
+
-
+
+
+
+
-
+
+
+
+
Wnt
-
-
-
-
50
250
500
50
250
500
-
-
50
250
500
 PROTAC (nM)
β-Catenin
100 kDa
Na/K ATPase
100 kDa
36 kDa
GAPDH
C.
B.
Membrane β-Catenin
Cyt/Nuc β-Catenin
Blot Quantification
-
+
dTAG47
HA
50 kDa
Fold Change
(β-Catenin/NaK ATPase)
Fold Change
(β-Catenin/GAPDH)
36 kDa
GAPDH
-
+
dTAG47
-
+
+
+
+
-
+
+
+
+
Wnt
-
-
-
-
 PROTAC (nM)
50
250
500
50
250
500
Supplemental Figure S5: Cereblon-based dTAG PROTAC dTAG 47 did not robustly degrade β-catenin in HEK293FT full dTAG KI cells.

### Slide 6
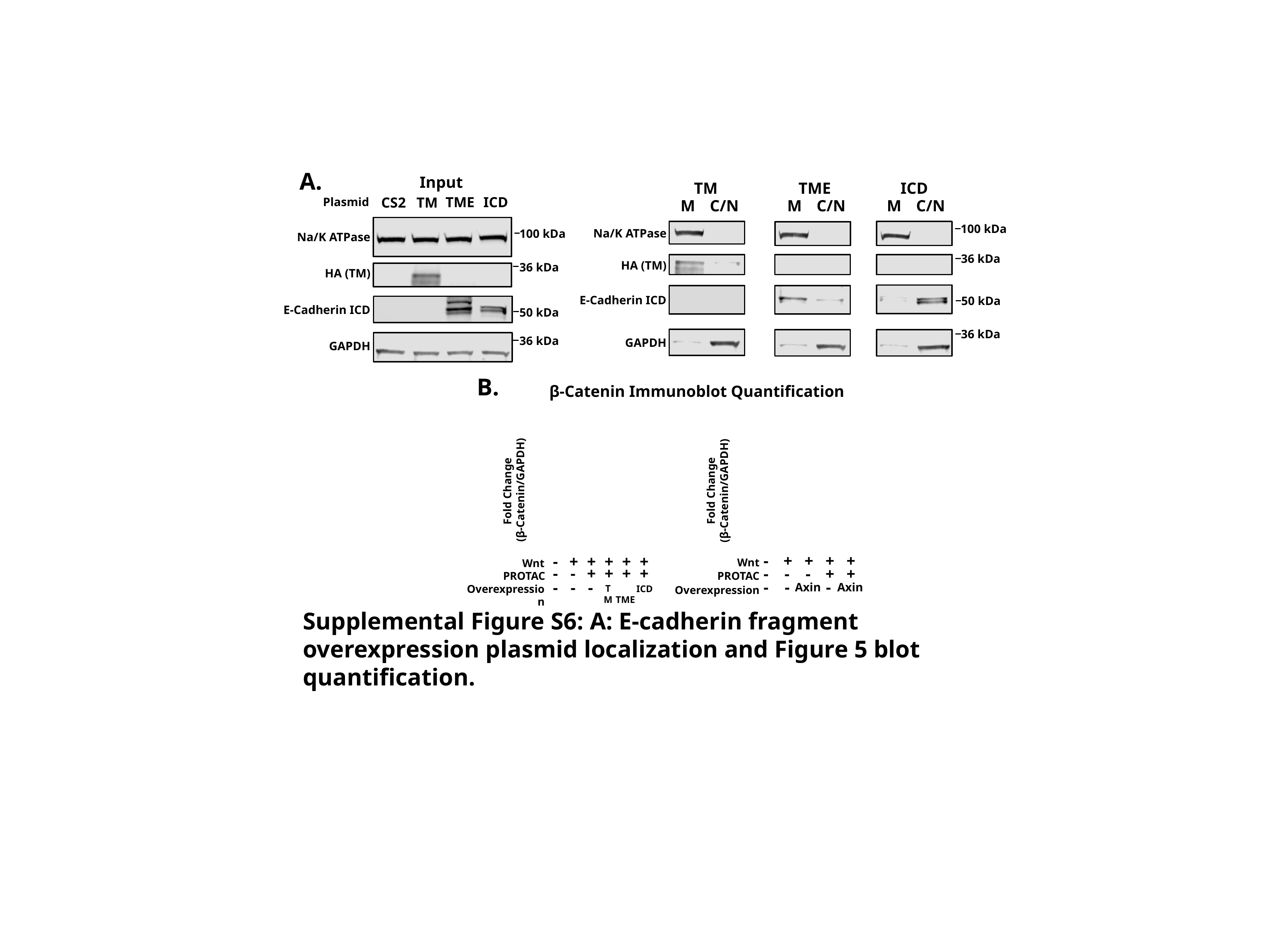

A.
Input
TME
ICD
TM
TME
ICD
CS2
TM
Plasmid
C/N
C/N
C/N
M
M
M
100 kDa
Na/K ATPase
100 kDa
Na/K ATPase
36 kDa
HA (TM)
36 kDa
HA (TM)
E-Cadherin ICD
50 kDa
E-Cadherin ICD
50 kDa
36 kDa
36 kDa
GAPDH
GAPDH
B.
β-Catenin Immunoblot Quantification
Fold Change
(β-Catenin/GAPDH)
Fold Change
(β-Catenin/GAPDH)
-
+
+
+
+
-
+
+
+
+
+
Wnt
Wnt
-
-
+
+
+
+
-
-
-
+
+
PROTAC
PROTAC
-
-
-
-
-
-
Axin
Axin
Overexpression
TM
ICD
 TME
Overexpression
Supplemental Figure S6: A: E-cadherin fragment overexpression plasmid localization and Figure 5 blot quantification.

### Slide 7
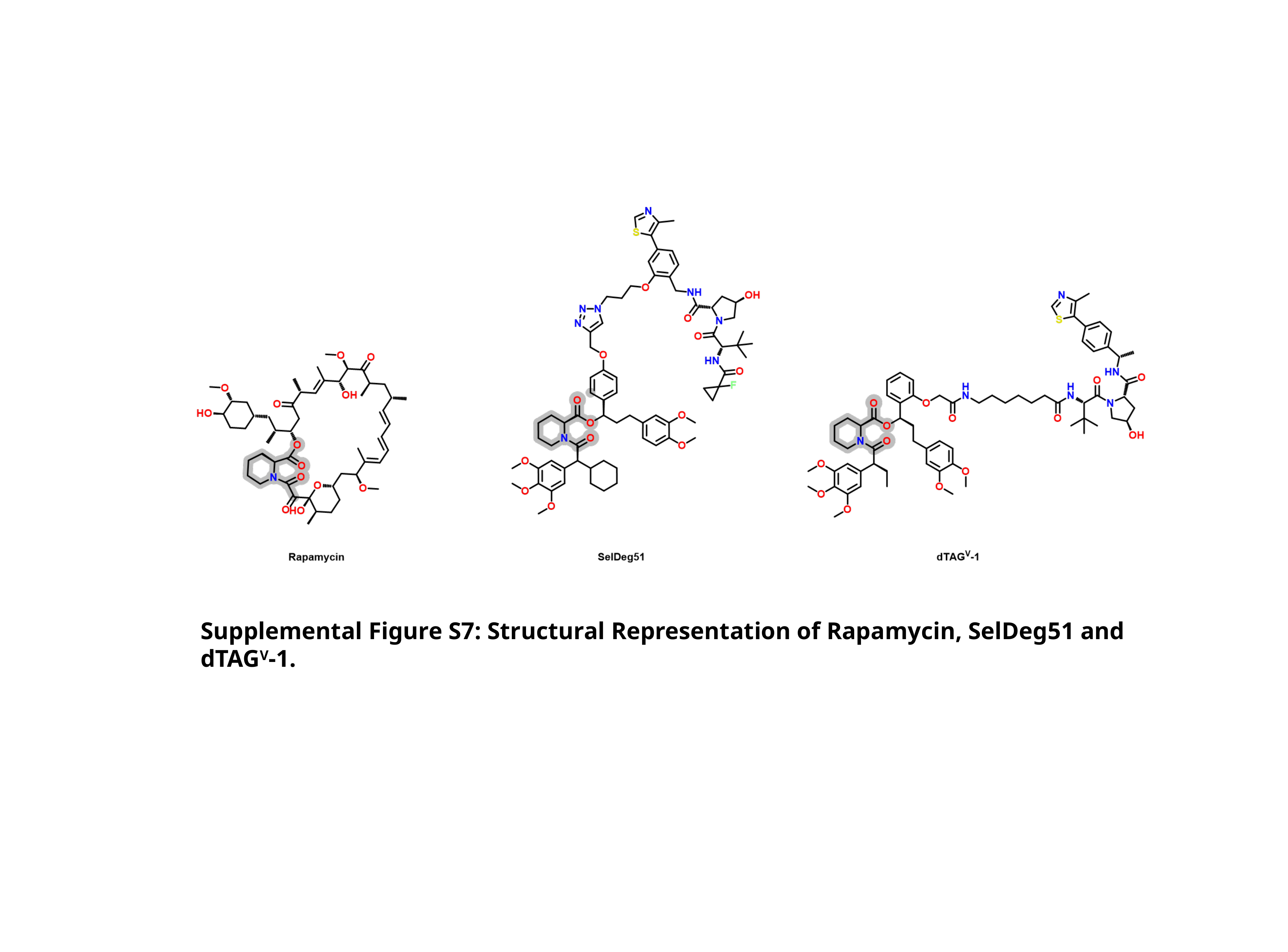

Supplemental Figure S7: Structural Representation of Rapamycin, SelDeg51 and dTAG^V^-1.

### Slide 8
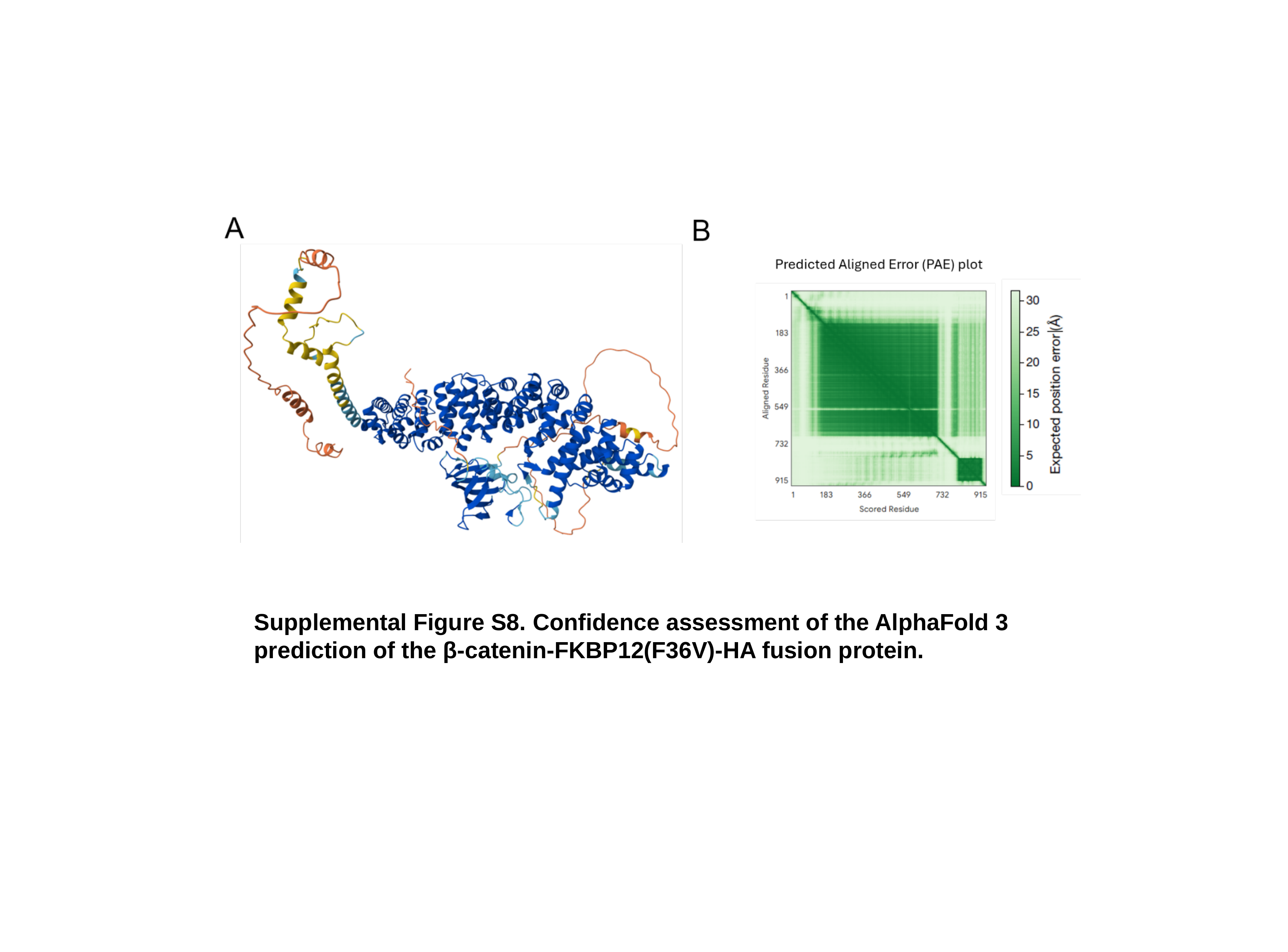

Supplemental Figure S8. Confidence assessment of the AlphaFold 3 prediction of the β-catenin-FKBP12(F36V)-HA fusion protein.
